# LUMINAS: An accessible spatial proteomics framework for interrogating the nervous system in development and disease

**DOI:** 10.64898/2026.12.10.773089

**Authors:** Shane P. D’Souza, Mallie Higgins, Brent K. Young, Joshua D. F Shahrokh, Diana Nardini, Austen Fisher, Rosa Marie Salazar, Jeffrey L. Goldberg, Ronald R. Waclaw, J. Elliott Robinson

**Affiliations:** Rasopathy Program, Division of Experimental Hematology & Cancer Biology, Cincinnati Children’s Hospital Medical Center, Cincinnati OH; Neuroscience Graduate Program (NGP), University of Cincinnati College of Medicine, Cincinnati OH; Mary M. and Sash A. Spencer Center for Vision Research, Byers Eye Institute, Standford University, Palo Alto, CA; University of Cincinnati College of Medicine, Cincinnati OH; Department of Pediatrics, University of Cincinnati College of Medicine, Cincinnati, OH; Univeristy of Cincinnati Cancer Center, University of Cincinnati College of Medicine, Cincinnati OH

**Keywords:** Spatial proteomics, forebrain development, white matter, NF1, retinal ganglion cells

## Abstract

Understanding the molecular and spatial complexity of the nervous system requires approaches that capture proteins within their native cellular environments. Here, we describe LUMINAS (layered uncovering of molecules via iterative neuro-antibody staining), an accessible spatial proteomic framework that expands the molecular resolution of conventional immunofluorescence experiments, and Callisto, an accompanying analysis R package. LUMINAS facilitates successive rounds of immunolabeling in sections of neural tissue and wholemount preparations. We demonstrate its utility in uncovering developmental trajectories within the embryonic forebrain, capturing differentiation state-dependent alterations in intracellular signaling following *Nf1* loss in the developing white matter, and identifying differentially vulnerable retinal ganglion cell (RGC) populations and vascular alterations in a mouse model of optic pathway glioma associated with neurofibromatosis type 1 (NF1). Furthermore, we establish a framework for leveraging existing brain cell atlases to inform antibody panel design and cross-modally assign putative cellular identities. Together, these approaches facilitate the incorporation of spatial proteomics into conventional microscopy experiments to interrogate neural development and disease.

## INTRODUCTION

The development and function of the mammalian nervous system depend on the molecular properties of its constituent cells, their spatial organization, and their interactions. Recent advances in single-cell and spatial transcriptomics have revealed several thousand transcriptionally distinct cellular populations within the mouse brain and provided considerable insight into their spatial organization^1^. However, many processes integral to neuronal development and plasticity, including protein trafficking, local translation, synaptic architecture, and post-translational modifications, are not directly captured by transcriptomic measurements^2,3^. Furthermore, proteomic analyses of the developing human brain have revealed considerable discordance between transcript and protein abundance, particularly among genes implicated in neurodevelopmental disorders^4^. Thus, understanding the development, function, and dysfunction of the nervous system necessitates approaches that interrogate the abundance, spatial organization, and biochemical state of proteins within their native cellular environments.

Over the past decade, spatial proteomic technologies have afforded investigators the ability to visualize tens of proteins within individual tissue specimens. These include approaches that employ metal-conjugated or oligonucleotide-conjugated antibodies, as well as those that rely on successive rounds of immunofluorescence (IF) and fluorophore inactivation or antibody elution^5–7^. While these technologies have considerably expanded the molecular resolution attainable through microscopy, the implementation of several of these approaches necessitates access to specialized instrumentation, reagents, or experimental infrastructure. Furthermore, existing workflows have been optimized primarily for relatively thin sections of tissue, presenting additional considerations for their application to neural tissue, wherein the preservation of three-dimensional cellular and subcellular architecture is often desirable. Recent efforts to adapt iterative IF for the study of neural tissue have demonstrated the considerable utility of these approaches in resolving the cellular organization of pathological microenvironments^8^.

Given that conventional IF microscopy approaches are ubiquitously implemented in neuroscience, we reasoned that the broader utility of spatial proteomics may lie not solely in the development of increasingly sophisticated imaging platforms, but rather in expanding the molecular resolution of experiments that investigators routinely perform. An affordable and flexible approach that permits additional proteins to be visualized within previously imaged specimens would enable investigators to extend the scope of an experiment as new biological questions arise, without necessitating the collection of additional tissue. Furthermore, the wealth of information regarding cellular identities generated through single-cell and spatial transcriptomic approaches presents an opportunity to rationally select combinations of proteins with which to interrogate specific cellular populations and biological processes. Rather than necessitating exhaustive measurements of the proteome, such an approach would enable investigators to interrogate biologically informative subproteomes tailored to individual experimental questions. With these considerations in mind, we sought to develop an iterative IF approach that was compatible with relatively thick cryosections of neural tissue (40-50 µm; **Figure 1A**) and, importantly, could be implemented as an extension of conventional microscopy experiments without necessitating modifications to the initial immunolabeling and imaging procedures.

**Figure 1.**
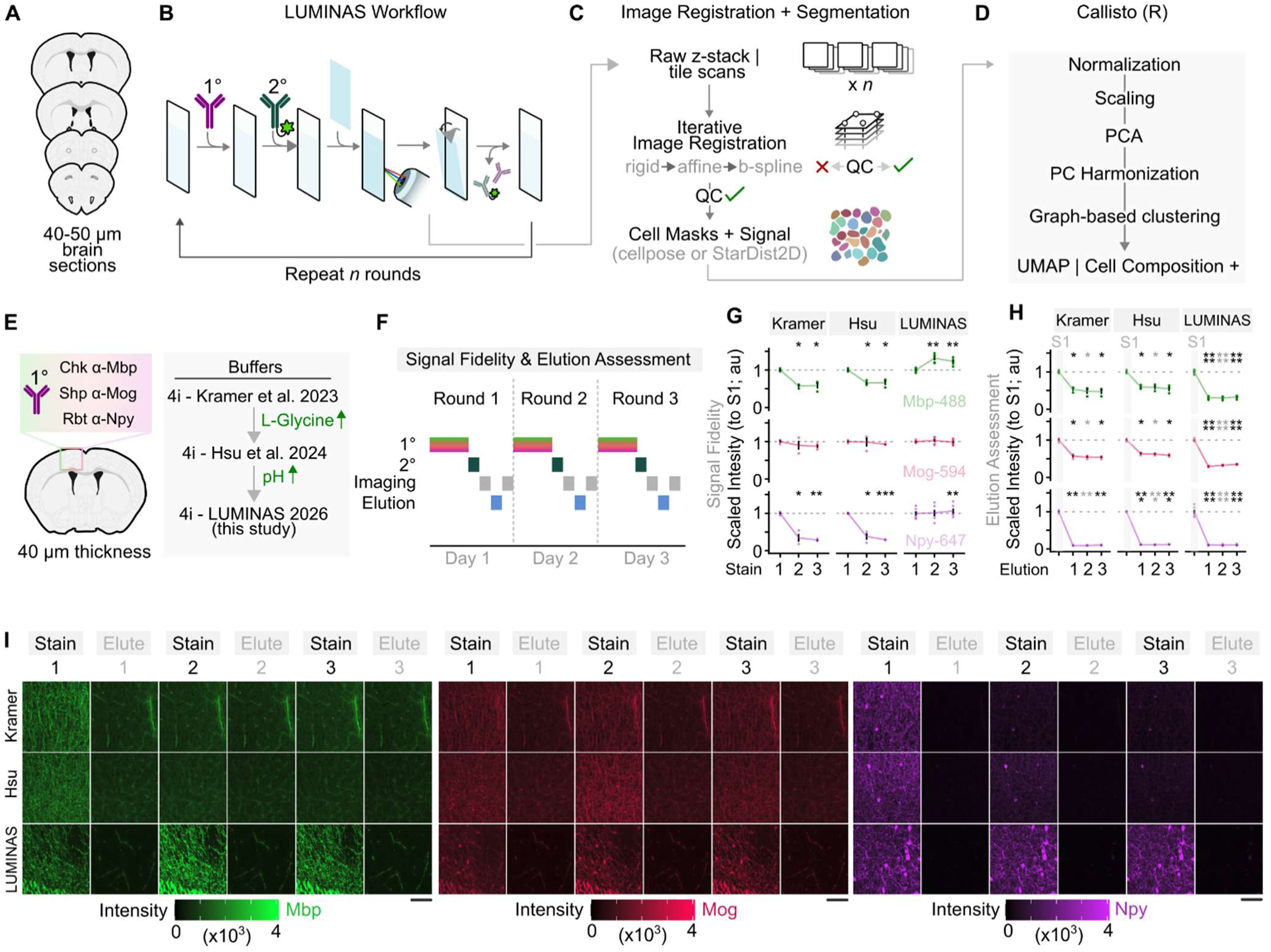
LUMINAS enables successive rounds of immunolabeling in relatively thick sections of neural tissue. (A) Schematic representation of the application of LUMINAS to sections of neural tissue of varying thicknesses. (B) Schematic representation of the LUMINAS workflow, comprising successive rounds of immunolabeling, fluorescence microscopy, and antibody elution. Up to three proteins are visualized during each round of immunolabeling, along with a nuclear counterstain employed for subsequent image registration. (C) Image processing workflow employed to generate spatially resolved single-cell protein expression data from LUMINAS images. Images acquired across successive rounds of immunolabeling are subjected to rigid, affine, and B-spline transformations, followed by registration quality control, cellular segmentation, and extraction of protein-associated fluorescence intensities. (D) Schematic representation of Callisto, an R-based computational framework for the analysis of spatially resolved single-cell protein expression data, encompassing fluorescence intensity transformation and scaling, dimensionality reduction, dataset harmonization, and graph-based clustering. (E) Experimental design employed to assess the efficacy of antibody elution and the fidelity of successive rounds of immunolabeling for Mbp, Mog, and Npy in coronal sections of the mouse brain (40 µm) using the Kramer, Hsu, and LUMINAS elution buffers. (F) Timeline of successive rounds of immunolabeling, imaging, and antibody elution performed over three consecutive days. (G and H) Relative fluorescence intensities associated with Mbp, Mog, and Npy following successive rounds of immunolabeling (G) and antibody elution (H). Mean fluorescence intensities were normalized to the corresponding buffer-specific mean obtained during the initial round of immunolabeling. Data are presented as mean ± SEM; n = 3 images each for the Kramer and Hsu et al. elution buffers and n = 6 images for the LUMINAS elution buffer. Comparisons with the initial round of immunolabeling were performed using two-sided paired t-tests, with Benjamini–Hochberg correction for multiple comparisons, independently for each protein and elution buffer. (I) Representative fluorescence images depicting immunoreactivity for Mbp, Mog, and Npy following successive rounds of immunolabeling and antibody elution using the indicated elution buffers. ns, not significant; *P* < 0.05 (*)*, P <* 0.01 (**)*, P <* 0.001 (***), and *P* < 0.0001 (****), based on adjusted P values.

Here, we describe LUMINAS (layered uncovering of molecules via iterative neuro-antibody staining), an open source, cost effective, benchtop spatial proteomics platform that requires no specialized reagents or equipment. Using this technique, we resolved the molecular and spatial properties of differentiating cells in the embryonic forebrain, assessed differentiation state-dependent alterations in intracellular signaling following the loss of *Nf1* tumor suppressor gene in the brain’s white matter, and identified populations of retinal ganglion cells that may be differentially vulnerable to degeneration in a mouse model of optic pathway glioma. Finally, we establish a framework by which existing transcriptomic and spatial cell atlases can be leveraged to inform the design of spatial proteomic experiments and relate the cellular populations resolved using LUMINAS to an established molecular and anatomical taxonomy. Together, these approaches provide investigators with a means of interrogating biologically informative subproteomes within the context of conventional microscopy experiments, thereby expanding the scope of biological questions that can be addressed through the study of proteins *in situ*.

## RESULTS

### LUMINAS preserves the fidelity of successive rounds of immunolabeling in thick sections of neural tissue

LUMINAS is a benchtop spatial proteomic framework derived from iterative indirect immunofluorescence imaging (4i). LUMINAS employs a modified elution buffer that is similar to that recently described by Hsu et al., 2024^9^ but is prepared at a higher pH to increase its compatibility with cryosectioned neural tissue (pH = 3.0; **Table S1**). In its simplest implementation, tissue is subjected to conventional indirect IF, imaged, and incubated in the LUMINAS elution buffer prior to subsequent rounds of immunolabeling, obviating the need for specialized blocking or imaging buffers (**Figure 1B**). Images acquired across successive rounds of immunolabeling are registered using a common nuclear counterstain, permitting the reconstruction of multiplexed images from which spatially resolved single-cell protein expression data are extracted (**Figure 1C**). We additionally developed Callisto, an R-based computational framework with wrapper functions to facilitate the identification of molecularly distinct cellular populations and interrogation of their molecular properties, relative abundance, and spatial organization (**Figure 1D**). Protocols to generate and use the LUMINAS buffer, imaging procedures, and validated antibodies have been made publicly available on protocols.io^10^ (LUMINAS V1 20206: https://doi.org/10.17504/protocols.io.36wgq29z3gk5/v1).

To assess whether the LUMINAS elution buffer was effective in facilitating successive rounds of immunolabeling in relatively thick sections of neural tissue, we compared its performance with that of two previously described 4i elution buffers^7,9,11^. To this end, we selected three proteins, myelin basic protein (Mbp), myelin oligodendrocyte glycoprotein (Mog), and neuropeptide Y (Npy), which exhibit distinct patterns of subcellular localization within the mouse brain. Coronal sections of the mouse brain (40 µm) were subjected to three successive rounds of immunolabeling for these proteins, with fluorescence images acquired prior to and following each round of antibody elution (**Figures 1E and 1F**). This permitted us to assess both the efficacy of individual elution buffers in removing fluorescence associated with previously bound antibodies and their ability to preserve the immunoreactivity of the corresponding antigens across successive rounds of immunolabeling.

We find that the fluorescence intensities associated with Mbp and Npy immunolabeling were diminished across successive rounds of staining when employing either of the previously described 4i elution buffers (**Figure 1G**). This was particularly apparent for Npy, for which a substantial reduction in fluorescence intensity was observed following a single round of elution. Interestingly, fluorescence intensities associated with Mog immunolabeling were largely maintained irrespective of the elution buffer employed. In contrast, when employing the LUMINAS elution buffer, fluorescence intensities associated with all three proteins were maintained or enhanced across successive rounds of immunolabeling (**Figure 1G**). Despite the reduction in immunolabeling observed with the previously described 4i buffers, considerable residual fluorescence associated with Mbp and Mog was evident following elution (**Figure 1H**). LUMINAS elution buffer more effectively reduced residual fluorescence associated with these proteins while retaining the capacity for their subsequent immunolabeling (**Figures 1H**, **I**). For Npy, all three elution buffers substantially reduced fluorescence following elution, but only the LUMINAS buffer permitted the recovery of fluorescence intensities comparable to those observed during the initial round of immunolabeling (**Figure 1G-I**).

While analyses of fluorescence intensity provide a measure of the fidelity of iterative immunolabeling, they do not necessarily inform us of the extent to which the spatial distribution of fluorescence is maintained across successive rounds. To assess this, we first registered images acquired across multiple rounds of immunolabeling using the fluorescence associated with the nuclear counterstain (Hoechst). Registration substantially improved the spatial correspondence of Hoechst fluorescence across successive imaging rounds, as determined by normalized cross-correlation, and permitted the identification of individual images for which registration was unsuccessful (**Figure S1A-B**). We then assessed the pixel-wise correlation of fluorescence intensities associated with Mbp, Mog, and Npy between successive rounds of immunolabeling. For all three proteins, we observed greater correlations in tissue sections subjected to elution with the LUMINAS buffer than in those subjected to elution with either of the previously described 4i buffers (**Figure S1C**). Consistent with this, the distributions of fluorescence intensities between successive rounds of immunolabeling were more closely aligned along the line of unity in tissue sections processed using LUMINAS (**Figure S1D**). This was also apparent upon superimposition of fluorescence images acquired across three successive rounds of immunolabeling, wherein the spatial distributions of Mbp, Mog, and Npy were largely conserved (**Figure S1E**).

To further assess the efficacy of antibody elution and the quality of immunolabeling, we generated protein-specific fluorescence masks using pixels with intensities at or above the 80th percentile of fluorescence intensities observed during the initial round of immunolabeling (**Figure S1F**). Application of these masks to images acquired across subsequent rounds of staining and elution permitted us to assess changes in fluorescence within regions initially enriched for each protein. We find that the LUMINAS elution buffer was more effective at reducing fluorescence within these regions, with elution efficiencies approaching unity for all three proteins (**Figure S1G**). Furthermore, the signal-to-background ratios associated with Mbp, Mog, and Npy immunolabeling were greater in tissue sections processed using LUMINAS than in those processed using the previously described 4i buffers (**Figure S1H**). Following elution, signal-to-background ratios approached unity irrespective of the elution buffer employed (**Figure S1I**).

Taken together, these data suggest that modifications to existing 4i elution chemistry permit more effective removal of antibody-associated fluorescence in thick sections of neural tissue while preserving the capacity for subsequent immunolabeling. Importantly, the maintenance of both fluorescence intensity and its spatial distribution across successive rounds of immunolabeling, in the absence of specialized imaging buffers, provides a means by which conventional microscopy experiments can be extended to characterize the molecular properties of individual cells within the brain.

### LUMINAS resolves the spatial organization and developmental trajectories of neuronal populations in the embryonic forebrain

Having established the fidelity of successive rounds of immunolabeling, we sought to determine whether LUMINAS could be used to study the molecular and spatial organization of cells across larger expanses of the brain. As a starting point, we elected to study the developing rather than the adult mouse brain, focusing our analyses on the forebrain including the telencephalon and diencephalon at embryonic day 13 (E13). This additionally afforded us the opportunity to assess the compatibility of LUMINAS with considerably thinner sections of neural tissue (12 µm; **Figure 2A**). During development, the regionalization of the forebrain and the subsequent diversification of neuronal populations are governed by the combinatorial expression of transcription factors^12,13^. We therefore devised a panel of 14 transcription factors associated with the specification of neural progenitor identity and neuronal differentiation, which we visualized across 10 rounds of immunolabeling (**Figures 2A, B**).

**Figure 2.**
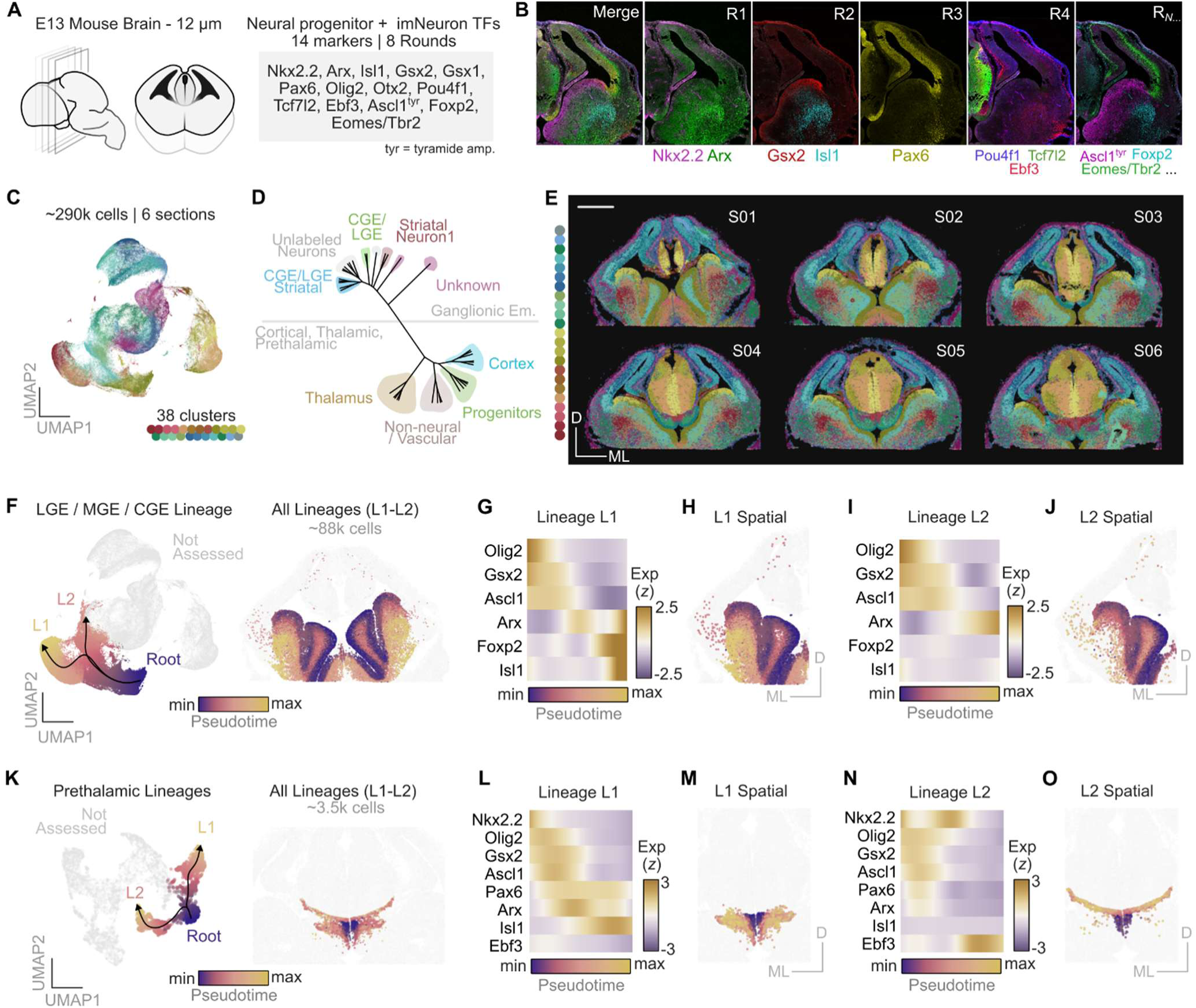
LUMINAS resolves the molecular and spatial dynamics of neuronal differentiation in the developing forebrain. (A) Schematic representation of the experimental approach employed to characterize the molecular properties of cells within coronal sections of the embryonic day 13 (E13) mouse forebrain (12 µm, *n =* 1 animal, 6 sections). Fourteen transcription factors associated with regional cellular identity and neuronal differentiation were visualized across 10 rounds of immunolabeling. (B) Representative fluorescence images obtained across successive rounds of immunolabeling, together with superimpositions depicting the spatial distributions of transcription factors within the developing forebrain. (C) Uniform manifold approximation and projection (UMAP) of single-cell protein expression data obtained from six coronal sections of the E13 mouse forebrain (∼290,000 cells). Cells are colored according to their assigned clusters (38 clusters). (D) Hierarchical relationships between cellular populations identified in (C), determined using Euclidean distances between cluster centroids in harmonized principal component space and Ward’s minimum variance method. (E) Spatial distribution of molecularly distinct cellular populations across the six coronal sections (S01–S06). Anatomical subdivisions of the developing forebrain are indicated. (F) Pseudotemporal analysis of cells associated with the ganglionic eminences (∼88,000 cells), revealing two putative developmental trajectories (L1 and L2). (G and I) Dynamics of transcription factor expression along trajectories L1 (G) and L2 (I), estimated using generalized additive models fitted to fluorescence intensities as a function of pseudotime. (H and J) Spatial distribution of cells associated with trajectories L1 (H) and L2 (J), colored according to their pseudotemporal states. (K) Pseudotemporal analysis of cells situated within the developing prethalamus (∼3,500 cells), revealing two putative developmental trajectories (L1 and L2). (L and N) Dynamics of transcription factor expression along prethalamic trajectories L1 (L) and L2 (N), estimated using generalized additive models. (M and O) Spatial distribution of cells associated with prethalamic trajectories L1 (M) and L2 (O), colored according to their pseudotemporal states. Pseudotemporal trajectories were inferred using Slingshot from UMAP coordinates and Louvain cluster assignments following DBSCAN-based filtering. Transcription factor expression profiles were estimated using Gaussian generalized additive models with cubic regression splines (k = 6). Pseudotemporal analyses are descriptive and represent inferred developmental trajectories rather than longitudinal measurements of individual cells. CTX, cortex; MGE, medial ganglionic eminence; LGE, lateral ganglionic eminence; CGE, caudal ganglionic eminence; ZLI, zona limitans intrathalamica; PTh, prethalamus; Th, thalamus; L, lineage.

While our initial image registration approach was largely effective in aligning images acquired across successive rounds of immunolabeling, we encountered instances wherein progressive distortions of the tissue compromised registration (**Figures S2A-C**). Incorporation of a preliminary affine transformation in FIJI prior to registration largely corrected these distortions (**Figures S2D-F**). We additionally assessed the compatibility of LUMINAS with tyramide-mediated signal amplification, which we employed to visualize Ascl1. Unlike conventional indirect IF, a substantial proportion of the fluorescence associated with Ascl1 immunolabeling was retained following successive incubations in the LUMINAS elution buffer (**Figures S2G-I**). As such, antibodies that require tyramide amplification should be performed at the end of LUMINAS experiments as to avoid losing imaging channels.

Application of Callisto to single-cell protein expression data obtained from six coronal sections of the E13 mouse brain (∼290,000 cells) resolved 38 molecularly distinct cellular populations (**Figures 2C&D**). Upon visualization of their spatial distributions, we find that populations of cells associated with anatomically distinct subdivisions of the developing forebrain, including the cortex, ganglionic eminences, thalamus, prethalamus, and zona limitans intrathalamica (ZLI), were readily resolved (**Figure 2E**). Interestingly, within several of these subdivisions, molecularly distinct populations of cells exhibited spatial distributions characteristic of the ventricular, subventricular, and mantle zones. We therefore sought to determine whether the molecular properties of these cells could be used to infer developmental trajectories associated with neuronal differentiation.

The medial, lateral, and caudal ganglionic eminences (MGE, LGE, and CGE, respectively) constitute major neurogenic domains of the developing subpallium^14,15^. Within the LGE, interactions between Gsx2 and Ascl1 regulate the balance between progenitor expansion and neuronal differentiation^16^. Pseudotemporal analyses of cells associated with the ganglionic eminences (∼88,000 cells) resolved two putative developmental trajectories (L1 and L2; **Figure 2F**). Common to both trajectories was a progressive reduction in the expression of Olig2, Gsx2, and Ascl1, coincident with an increase in Arx expression, a known marker of interneurons^17,18^ (**Figures 2G & 2I**). However, the trajectories diverged with respect to their expression of Isl1 and Foxp2, both of which were enriched at later pseudotemporal states along L1. Given the role of Isl1 in the specification of striatonigral projection neurons, the molecular properties of L1 are consistent with the differentiation of a subset of striatal neurons^19,20^. Furthermore, the progression of cells through pseudotemporal states along both trajectories was closely associated with their displacement from the ventricular surface (**Figures 2H & 2J**).

We next sought to determine whether we could resolve developmental trajectories within a considerably smaller subdivision of the developing forebrain, the prethalamus in the diencephalon. Situated rostral to the ZLI, a Shh-expressing signaling center that demarcates the thalamus from the prethalamus, which gives rise to several populations of predominantly GABAergic neurons^21,22^. Pseudotemporal analyses of prethalamic cells (∼3,500 cells) resolved two putative developmental trajectories (**Figure 2K**). While both trajectories were characterized by a reduction in transcription factors associated with neural progenitor identity, they differed considerably in the dynamics of Isl1, Ebf3, and Nkx2.2 expression (**Figures 2L & 2N**). Of particular interest was the diminished Ascl1 expression associated with an increase in Isl1 expression along L1, consistent with the recently described Ascl1–Isl1 transcriptional cascade associated with the specification of neurons of the thalamic reticular nucleus^23^. In contrast, cells associated with L2 exhibited a more prolonged expression of Nkx2.2 and an enrichment of Ebf3 at later pseudotemporal states. Upon visualization of their spatial distributions, we found that cells associated with these trajectories occupied distinct territories emerging from the prethalamus, with the molecular properties of L2 consistent with those of developing neurons of the ventral lateral geniculate nucleus (vLGN), a subset of which express Nkx2.2^24,25^ (**Figures 2M & 2O**).

Similar analyses of cells within the developing thalamus and cerebral cortex resolved additional developmental trajectories (**Figures S2J–S2O**). Trajectories associated with the dorsal thalamus^26^ and epithalamus were distinguished by the dynamics of several transcription factors, including Tcf7l2, Pou4f1, and Ebf3, consistent with the molecular diversification of neurons arising from prosomere 2. Within the developing cortex, we resolved three trajectories, one of which exhibited a reduction in Pax6 expression with an increase in Eomes expression, consistent with the transition of radial glial progenitors to intermediate progenitors during cortical neurogenesis^27^. As in the ganglionic eminences and prethalamus, the pseudotemporal states of these cells were closely associated with their spatial organization in the developing forebrain.

Together, these data demonstrate that the expression of a relatively small number of proteins can be used to resolve considerable molecular heterogeneity within the developing nervous system. Furthermore, despite assessing cells at a single developmental age, we were able to infer transcription factor dynamics consistent with previously described developmental programs and relate these dynamics to the spatial organization of differentiating neurons.

### Loss of *Nf1* alters the cellular composition and signaling dynamics of the developing white matter

Given the ability of LUMINAS to resolve the molecular properties of differentiating cells, we next sought to determine whether it could be used to identify perturbations to cellular differentiation in a genetic model of disease with apparent changes in cellular composition and cell signaling pathways. Neurofibromin, the Ras-GAP encoded by the *NF1* gene, is a negative regulator of the Ras small GTPase, and neurofibromin loss leads to enhanced signaling through the mitogen-activated protein kinase (MAPK) signaling cascade (Ras-Raf-MEK-ERK). Pathogenic mutations in the NF1 gene cause neurofibromatosis type 1 (NF1), a neurodevelopmental disorder and tumor predisposition syndrome that affects ∼1 in 3000 individuals^28,29^. Children and adolescents with NF1 exhibit abnormal myelination and structure of the brain’s white matter, qne in mouse models, *Nf1* loss leads to an accumulation of oligodendrocyte precursor cells (OPCs), deficits in oligodendrocyte differentiation, and alterations in myelin ultrastructure^30–32^. We therefore employed LUMINAS to understand how the loss of *Nf1* influences the molecular properties of cells within the developing corpus collosum of *Olig2^Cre^;Nf1^fl/fl^* mice at postnatal day 14 during developmental myelination (P14; **Figure 3A**).

**Figure 3.**
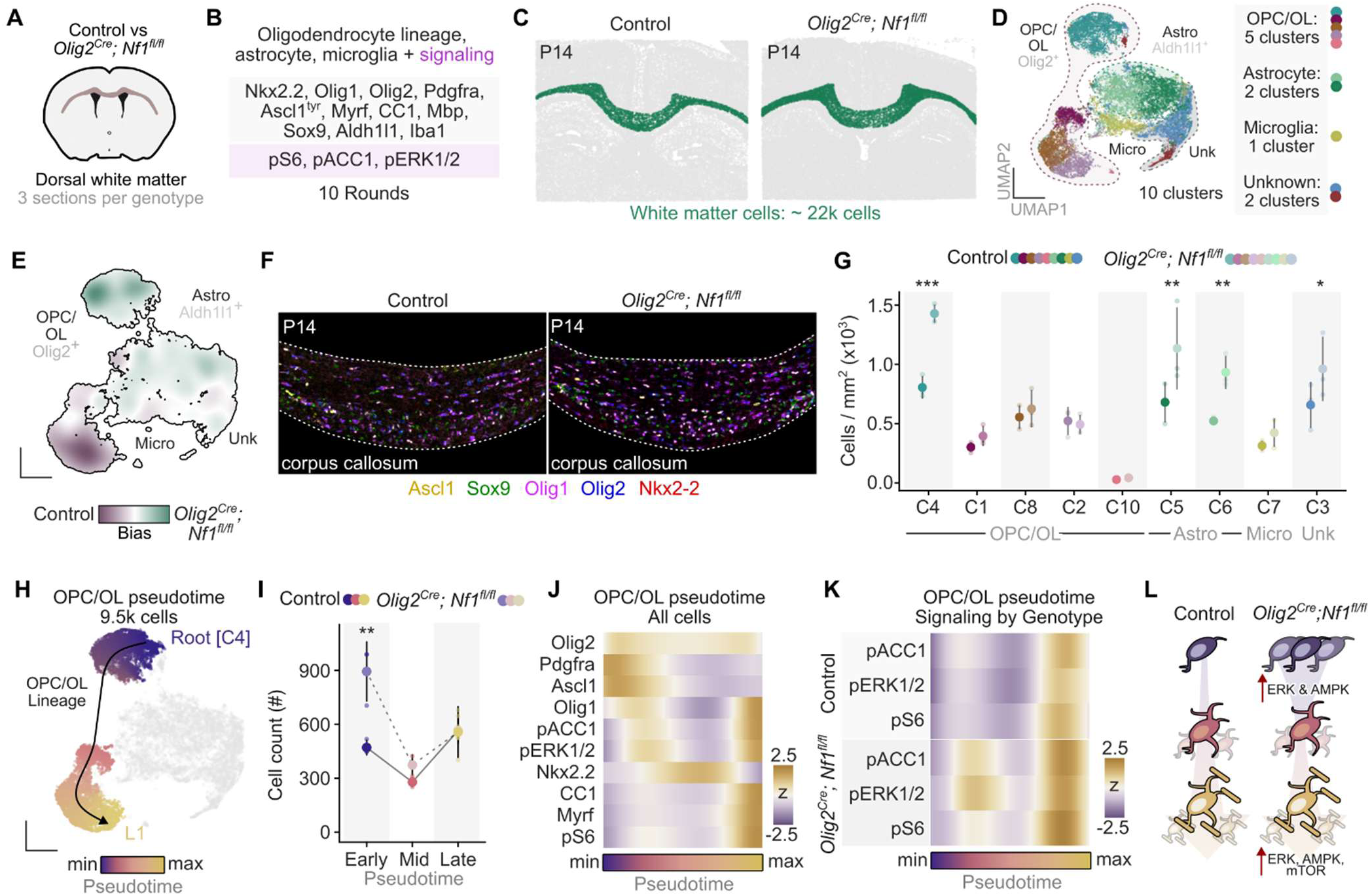
LUMINAS resolves alterations in cellular composition and intracellular signaling associated with the loss of Nf1 in the developing white matter. (A) Schematic representation of the experimental approach employed to characterize the molecular properties of cells within the dorsal white matter of control and *Olig2^Cre^; Nf1^fl/fl^* mice at postnatal day 14 (P14). Three coronal sections were analyzed per genotype. (B) Antibody panel comprising proteins associated with glial identity and differentiation, together with phosphorylated proteins associated with intracellular signaling. Proteins were visualized across 10 rounds of immunolabeling. Ascl1 was additionally visualized using tyramide signal amplification (tyr). (C) Spatial distribution of cells situated within the dorsal white matter (green) of representative coronal sections of the forebrain from control and *Olig2^Cre^; Nf1^fl/fl^* mice. Approximately 22,000 cells were included in subsequent analyses. (D) UMAP of single-cell protein expression data obtained from cells within the dorsal white matter. Cells are colored according to their assigned clusters (10 clusters). Putative cellular identities are indicated. Phosphorylated proteins were excluded from dimensionality reduction and clustering. (E) Genotype-associated differences in the distribution of cells in UMAP space, determined from differences in two-dimensional kernel density estimates. Regions relatively enriched for cells from control and *Olig2^Cre^; Nf1^fl/fl^* mice are depicted in purple and green, respectively. (F) Representative multiplex fluorescence images of the corpus callosum of control and *Olig2^Cre^; Nf1^fl/fl^* mice at P14. The boundaries of the corpus callosum are delineated by dashed lines. (G) Density of cells belonging to the indicated molecularly defined cellular populations within the dorsal white matter of control and *Olig2^Cre^; Nf1^fl/fl^* mice. Data are presented as mean ± SD; n = 3 sections per genotype. Genotype-associated differences were assessed using a linear mixed-effects model incorporating genotype, cluster identity, and their interaction as fixed effects and image identity as a random intercept, followed by pairwise comparisons of estimated marginal means with Benjamini–Hochberg correction. (H) Pseudotemporal analysis of oligodendrocyte lineage cells (∼9,500 cells), using cells associated with cluster 4 (C4) as the origin of the inferred developmental trajectory. (I) Number of oligodendrocyte lineage cells associated with early (0 ≤ pseudotime < 5), intermediate (5 ≤ pseudotime < 10), and late (pseudotime ≥ 10) pseudotemporal states in control and *Olig2^Cre^; Nf1^fl/fl^* mice. Data are presented as mean ± SD; n = 3 sections per genotype. Genotype-associated differences were assessed using a linear mixed-effects model incorporating genotype, pseudotemporal category, and their interaction as fixed effects and image identity as a random intercept, followed by pairwise comparisons of estimated marginal means with Benjamini–Hochberg correction. (J) Dynamics of protein expression and phosphorylation across the inferred oligodendrocyte differentiation trajectory, estimated using generalized additive models fitted to cells from both genotypes. (K) Dynamics of pACC1, pERK1/2, and pS6 abundance as a function of pseudotime in oligodendrocyte lineage cells from control and *Olig2^Cre^; Nf1^fl/fl^* mice. Genotype-specific generalized additive models were fitted using a common pseudotemporal axis. (L) Schematic representation of alterations in oligodendrocyte lineage composition and intracellular signaling associated with the loss of Nf1. OPC, oligodendrocyte progenitor cell; OL, oligodendrocyte; Astro, astrocyte; Micro, microglia; Unk, unknown cellular identity. ns, not significant; *P* < 0.05 (*)*, P <* 0.01 (**)*, P <* 0.001 (***), and *P* < 0.0001 (****), based on adjusted P values.

We devised an antibody panel comprising 11 proteins associated with the identity^33–35^ and differentiation of oligodendrocytes, astrocytes, and microglia, along with three phosphorylated proteins (pERK1/2, pACC1, and pS6) associated with intracellular signaling. These proteins were visualized across 10 rounds of immunolabeling (**Figure 3B**). Application of Callisto to single-cell protein expression data obtained from six coronal sections (∼291,000 cells) resolved 18 molecularly distinct cellular populations, the spatial distributions of which were largely consistent with the anatomical organization of the forebrain (**Figures S3A-S3C**). To distinguish alterations in intracellular signaling from those associated with cellular identity, phosphorylated proteins were excluded from the dimensionality reduction, clustering, and pseudotemporal analyses (**Figure S3A**). In addition, we restricted our analyses to cells situated within the dorsal white matter region (∼22,000 cells; **Figures 3C & S3D**). Subsequent clustering of these cells resolved five populations of oligodendrocyte lineage cells, two populations of astrocytes, one population of microglia, with two populations of undetermined cellular identity (**Figure 3D**).

Examination of the relative distributions of cells from each genotype revealed that loss of *Nf1* was associated with an enrichment of a subset of oligodendrocyte lineage cells and astrocytes (**Figures 3E & 3F**). Quantification of the density of each cellular population revealed a pronounced increase in the oligodendrocyte lineage associated with cluster 4 (C4), whereas the densities of the remaining lineage populations were largely unaltered (**Figure 3G**). We additionally observed an increase in the densities of both astrocytic populations (C5 and C6) and a population of undetermined cellular identity (C3). These changes occurred in the absence of an appreciable change in the cross-sectional area of the white matter and were similarly apparent upon quantification of raw cell numbers (**Figures S3E–S3G**).

Given the accumulation of a specific population of oligodendrocyte lineage cells, we next determined whether the loss of *Nf1* influenced the distribution of these cells across different stages of differentiation. During oligodendrogenesis, the differentiation of OPCs is associated with the downregulation of Pdgfra and Ascl1, the induction of Nkx2.2, and the subsequent expression of proteins associated with differentiated oligodendrocytes, including Myrf and CC1^33–35^. Pseudotemporal analyses of oligodendrocyte lineage cells (∼9,500 cells), using C4 as the origin of the inferred developmental trajectory, recapitulated several features of this differentiation program (**Figures 3H&J**). While cells associated with either genotype were distributed across the entirety of the trajectory, we observed a pronounced accumulation of cells at earlier pseudotemporal states in *Olig2^Cre^;Nf1^fl/fl^* mice, with a reduction in their average pseudotime (**Figures 3I & S3H**). Interestingly, the number of cells associated with later pseudotemporal states was largely comparable between genotypes. Thus, at P14, the loss of *Nf1* preferentially increased the abundance of oligodendrocyte lineage cells exhibiting molecular properties characteristic of OPCs. This result is consistent with recent reports that loss of *NF1* heterozygosity in OPCs leads to positive selection and, subsequently, clonal expansion of these cells in the human brain^36^.

Given previous observations that ERK and mTOR signaling regulate distinct stages of oligodendrocyte differentiation and myelination, with high expression phospho-Acc1 in the corpus callosum, we reasoned that alterations in intracellular signaling following the loss of *Nf1* may be contingent upon the differentiation state of individual cells^37,38^. To this end, we examined fluorescence associated with phosphoERK1/2 (pERK1/2), phospho-Acc1, and phosphor-S6 (pS6) as a function of pseudotime, providing readouts associated with Ras/MAPK, AMPK, and mTOR-related signaling, respectively. Interestingly, in control mice, the abundance of these phosphorylated proteins varied non-monotonically across pseudotime, with relatively high levels of phosphorylation associated with later stages of oligodendrocyte differentiation **(Figures 3J & 3K**). While similar profiles were observed in *Olig2^Cre^;Nf1^fl/fl^* mice, the loss of *Nf1* was associated with elevated levels of pERK1/2 and pACC1 at earlier pseudotemporal states and elevated levels of all three phosphorylated proteins at later pseudotemporal states (**Figures 3K, S3I, & S3J**). Thus, alterations in intracellular signaling following *Nf1* loss were evident across multiple stages of oligodendrocyte differentiation and were not restricted to the population of OPCs that accumulated in these mice, suggesting complex regulation of sustained signaling pathway activation at distinct OPC/OL stages (**Figure 3L**).

Together, these data demonstrate the ability of LUMINAS to simultaneously resolve alterations in the cellular composition of a tissue and the intracellular signaling properties of its constituent cells. Furthermore, relating the abundance of phosphorylated proteins to the differentiation states of individual cells provides a means of distinguishing changes in intracellular signaling from changes in the relative abundance of molecularly distinct cellular populations.

### LUMINAS resolves the differential vulnerability of retinal ganglion cell populations in a mouse model of optic pathway glioma

We next sought to apply LUMINAS to substantially thicker neural tissue by employing this technology in wholemount preparations of the murine retina (**Figure 4A**). The retina comprises a diverse repertoire of molecularly and functionally distinct neuronal populations organized into highly stereotyped laminar circuits that transform visual information into parallel representations of the visual environment for transmission to the brain^39,40^. In addition to its neuronal constituents, the retina contains populations of glial and vascular-associated cells that contribute to the maintenance and function of these circuits. In contrast to cryosections of the brain, retinal wholemounts retain the three-dimensional architecture of the tissue, presenting additional challenges associated with antibody penetration and elution through the nerve fiber layer, as well as the preservation of tissue morphology and the registration of fluorescence volumes across successive rounds of immunolabeling^41^. We reasoned that the application of LUMINAS to retinal wholemounts would afford us the opportunity to interrogate the molecular diversity of retinal cellular populations while retaining information regarding their spatial organization across the retinal surface. Of particular interest to us were retinal ganglion cells (RGCs), which constitute the sole neuronal output of the retina and comprise over 40 molecularly distinct types that differ in their morphological and physiological properties, central projection patterns, and susceptibility to degeneration^42–44^.

**Figure 4.**
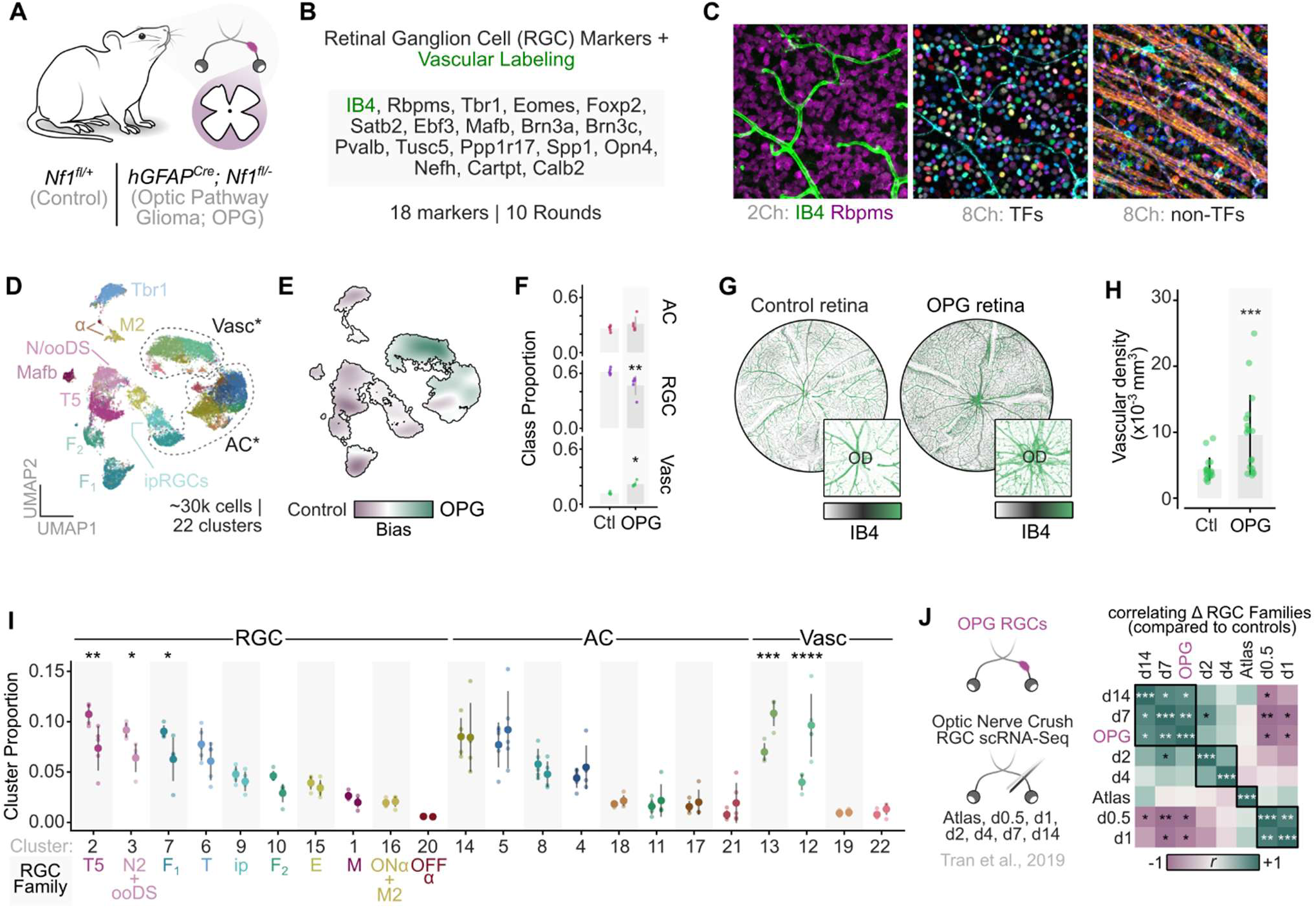
LUMINAS resolves alterations in retinal cellular composition and the differential representation of retinal ganglion cell populations in a mouse model of optic pathway glioma. (A) Schematic representation of the experimental approach employed to characterize the cellular composition of retinal wholemounts from *Nf1^fl/+^* control and *hGFAP^Cre^; Nf1^fl/−^* optic pathway glioma (OPG) mice. (B) Panel of 18 markers associated with retinal cellular identity and the retinal vasculature, visualized across 10 rounds of labeling. (C) Representative multiplex fluorescence images of the ganglion cell layer (GCL) of a retinal wholemount following LUMINAS. Superimpositions of fluorescence associated with isolectin B4 (IB4) and Rbpms (left), transcription factors (middle), and non-transcription factor proteins (right) are depicted. (D) UMAP of single-cell protein expression data obtained from retinal wholemounts (∼30,000 cells). Cells are colored according to their assigned clusters (22 clusters). Putative retinal ganglion cell (RGC) family identities, amacrine cell populations (AC), and vascular-associated cell populations (Vasc) are indicated. (E) Genotype-associated differences in the distribution of cells in UMAP space, determined from differences in two-dimensional kernel density estimates. Regions relatively enriched for cells from control and OPG mice are depicted in purple and green, respectively. (F) Relative abundance of cells assigned to amacrine cell, retinal ganglion cell, and vascular-associated populations in control and OPG mice. (G) Representative images of the retinal vasculature of control and OPG mice visualized using IB4. Insets depict the vasculature in the vicinity of the optic disc (OD) at higher magnification. (H) Retinal vascular volume in control and OPG mice, quantified from fluorescence z-stacks of IB4-labeled retinas. Data are presented as mean ± SD; n = 18 imaged retinal regions per genotype. Statistical significance was determined using a two-sided Wilcoxon rank-sum test (\*\*\**P* = 0.000578). (I) Relative abundance of molecularly distinct cellular populations identified in (D) in control and OPG mice. Putative RGC family identities are indicated below their corresponding cluster numbers. (J) Comparison of changes in the relative abundance of molecularly defined RGC families in OPG mice with those observed following optic nerve crush (ONC), derived from previously published single-cell transcriptomic data (Tran et al., 2019). Changes in relative abundance were expressed as log₂ ratios relative to the corresponding control populations. The correlation matrix depicts Pearson’s correlation coefficients (r), with significance assessed using two-sided Pearson correlation tests. For (F) and (I), data are presented as mean ± SD. Genotype-associated differences were assessed using linear mixed-effects models incorporating genotype, cellular class (F) or cluster identity (I), and their interaction as fixed effects and image identity as a random intercept, followed by pairwise comparisons of estimated marginal means with Benjamini–Hochberg correction. LUMINAS was performed on retinal wholemounts obtained from n = 2 mice per genotype. α, alpha RGCs; ooDS, ON–OFF direction-selective RGCs; ipRGCs, intrinsically photosensitive retinal ganglion cells; AC, amacrine cells; Vasc, vascular-associated cells; Ctl, control; OPG, optic pathway glioma. ns, not significant; *P* < 0.05 (*)*, P <* 0.01 (**)*, P <* 0.001 (***), and *P* < 0.0001 (****), based on adjusted P values.

To perform LUMINAS in retinal specimens, we devised a panel of 18 markers based largely on the molecular properties of RGC populations described in a single-cell transcriptomic atlas of the mouse retina^43^. These markers, which included isolectin B4 (IB4) to label the retinal vasculature, were visualized across 10 rounds of labeling (**Figures 4B & 4C**). Registration of images acquired across successive rounds of labeling permitted us to assess the molecular properties of individual cells within the ganglion cell layer (GCL; **Figures S4A & S4B**). Application of Callisto to these data (∼30,000 cells) resolved 22 molecularly distinct cellular populations, which we broadly assigned to RGCs, displaced amacrine cells (ACs), and vascular-associated cells (**Figure 4D**). Within the RGC populations, the expression of distinct combinations of proteins permitted us to assign putative RGC family identities, including those characterized by the expression of Tbr1 (T-RGCs), Foxp2 (F-RGCs), Tusc5 (T5-RGCs), and Eomes and Opn4 (intrinsically photosensitive RGCs; ipRGCs) (Figures **4D** **& S4C**)^45–47^.

We compared wildtype retinas to those from littermates genetically engineered to develop gliomas of the optic pathway (*hGFAP^Cre^;Nf1^fl/−^* mice) and have more severe vision loss than conventional models. Optic pathway gliomas (OPGs) occur in ∼15% of individuals with NF1^48^ and are thought to arise from a population of migrating *Nf1*-deficient glial progenitor cells^49,50^. 20-30% of individuals with NF1-associated OPGs experience vision loss^51^ as a result of injury to retinal ganglion cells (RGCs)^52^, although the extent to which distinct populations of RGCs are differentially affected is less well understood^53,54^. Upon examination of the distribution of cells from OPG and *Nf1^fl/+^* control mouse retinas (n = 2 mice per genotype) in protein expression space, we observed a relative paucity of RGCs and an enrichment of vascular-associated cells in OPG mice (**Figures 4E & 4F**). Consistent with the latter observation, visualization of the retinal vasculature using IB4 revealed a pronounced increase in vascular density in OPG mice, which was particularly apparent in the vicinity of the optic disc (**Figures 4G & 4H**). Given the close association between retinal astrocytes and the vasculature^55,56^, we additionally examined the distribution of Sox9-expressing astrocytes within the retinal nerve fiber layer. In an independent cohort of mice (*n* = 2 per genotype), we observed a considerable increase in the number of Sox9+ astrocytes, which was associated with a reduction in the number of Rbpms+ RGCs in OPG mice (**Figures S4D-S4F**). Thus, in addition to the previously described loss of RGCs, these data reveal alterations in the cellular and vascular composition of the retina in OPG mice.

We next sought to determine whether the reduction in the relative abundance of RGCs was uniform across the molecularly distinct RGC populations resolved using LUMINAS. Interestingly, the most pronounced reductions in relative abundance were observed in populations of RGCs putatively assigned to the T5, N2/ON–OFF direction-selective, and F-RGC families (**Figure 4I**). In contrast, several other RGC populations exhibited comparatively modest changes in their relative abundance. These observations suggested that molecularly distinct populations of RGCs may be differentially vulnerable to degeneration associated with OPGs.

Previous studies have demonstrated considerable differences in the resilience of molecularly distinct RGC types following optic nerve crush (ONC)^57^. Given that the loss of RGCs in OPG mice has similarly been associated with injury to their axons, we sought to determine whether the changes in RGC composition observed in OPG mice were comparable to those observed following ONC. To this end, we grouped the RGC types described by Tran et al., into their corresponding molecular families and correlated changes in their relative abundance following ONC with those observed in our LUMINAS dataset (**Figure 4J**). Interestingly, the changes in RGC family composition observed in OPG mice were significantly positively correlated with those observed at later time points following ONC (7 and 14 days) but negatively correlated with those observed shortly after ONC (0.5 and 1 day). Thus, despite considerable differences in the etiology and temporal progression of these two forms of optic nerve injury, the relative representation of molecularly distinct RGC populations in OPG mice exhibited striking similarities to that observed following ONC.

Together, these data demonstrate the successful application of LUMINAS to retinal circuits, which identified neuronal populations that may be differentially vulnerable to injury in the context of NF1-associated gliomas of the optic pathway. Furthermore, the correspondence between alterations in RGC family composition derived from LUMINAS and single-cell transcriptomic data suggests that molecularly defined cellular populations resolved using these two approaches can provide complementary insights into the cellular consequences of disease.

### Transcriptomic and spatial cell atlases inform the design and interpretation of LUMINAS experiments

In preceding experiments, the selection of proteins used to capture cellular identities was largely informed by prior knowledge of the molecular properties of the cells under investigation. However, given the considerable cellular heterogeneity of the mammalian nervous system, we sought to establish a more systematic approach to the design of LUMINAS experiments. Recent efforts to characterize the molecular properties of cells in the adult mouse brain have resolved several thousand transcriptionally distinct cellular populations, organized hierarchically into classes, subclasses, supertypes, and types. Furthermore, integration of single-cell RNA sequencing (scRNA-seq) data with spatial transcriptomic data obtained using multiplexed error-robust fluorescence in situ hybridization (MERFISH) has provided considerable insight into the spatial organization of these populations^58,59^. We reasoned that these complementary datasets, accessible through the Allen Brain Cell Atlas (ABCA), could be used to identify combinations of proteins that permit the resolution of predetermined cellular populations within a region of the brain (**Figure 5A**).

**Figure 5.**
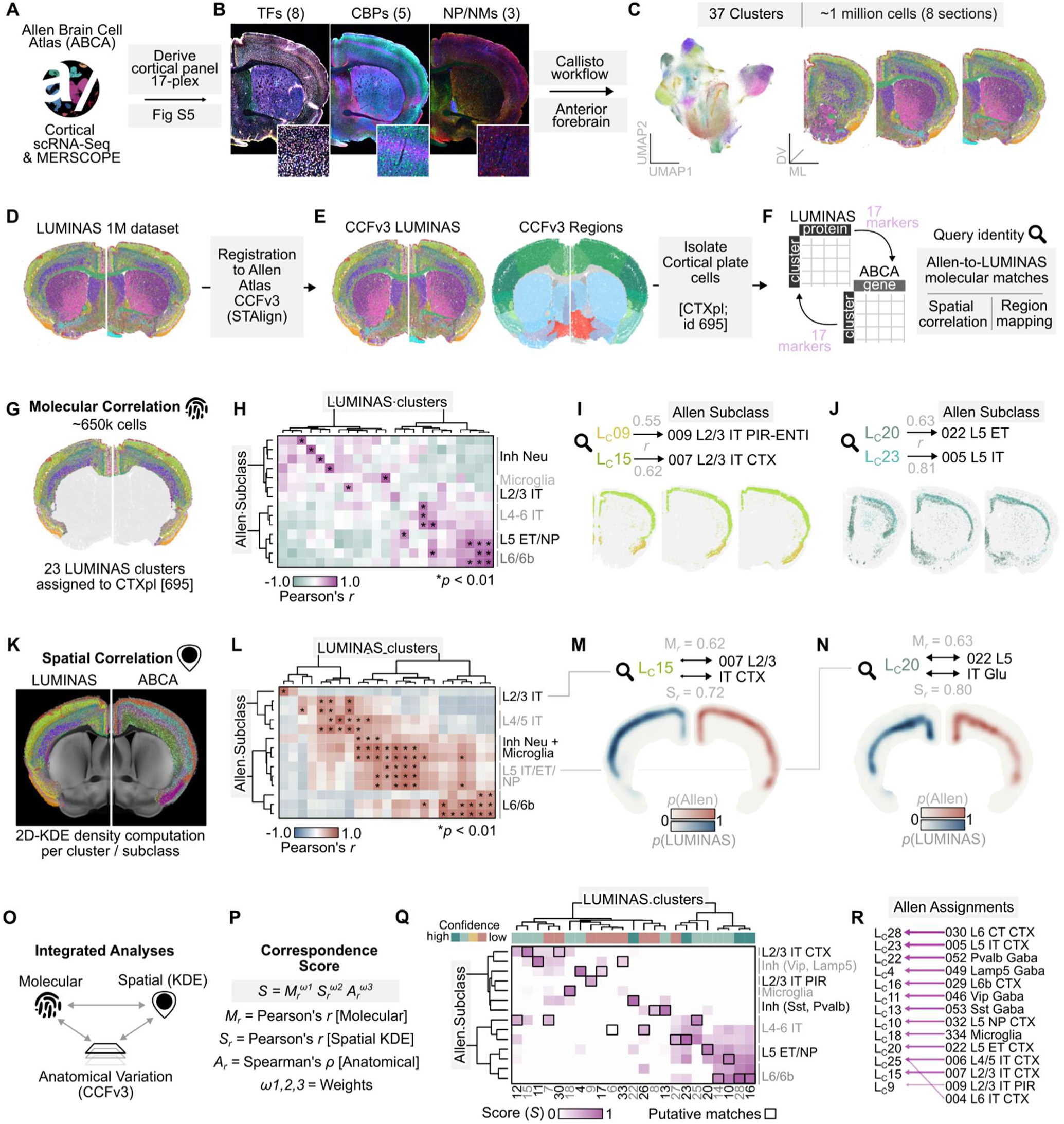
Integration of transcriptomic and spatial cell atlases to inform the design and interpretation of LUMINAS experiments. (A) Schematic representation of the approach employed to derive an antibody panel for the characterization of cortical cellular populations using single-cell RNA sequencing (scRNA-seq) and spatial transcriptomic data accessible through the Allen Brain Cell Atlas (ABCA). (B) Representative multiplex fluorescence images of a coronal section of the anterior forebrain obtained using the ABCA-derived antibody panel. Superimpositions of fluorescence associated with transcription factors (TFs), calcium-binding proteins (CBPs), and neuropeptides/neuromodulatory markers (NPs/NMs) are depicted. Insets depict regions of the cortex at higher magnification. (C) UMAP of single-cell protein expression data obtained from eight coronal sections of the anterior forebrain (∼1 million cells; 37 clusters), together with the spatial distribution of cells in three representative sections. (D and E) Registration of LUMINAS data to the Allen Mouse Brain Common Coordinate Framework version 3 (CCFv3) using STalign, permitting the assignment of cells to anatomically defined subdivisions of the brain. (F) Schematic representation of the approach employed to compare the molecular, spatial, and anatomical properties of cellular populations resolved using LUMINAS and those described in the ABCA. (G) Spatial distribution of cells assigned to the cortical plate (CTXpl; CCFv3 structure ID 695). Approximately 650,000 cells representing 23 LUMINAS clusters were included in these analyses. (H) Molecular correspondence between LUMINAS clusters and Allen subclasses, assessed using Pearson’s correlation coefficients (r) computed across the 17 shared molecular features. Positive correlations with unadjusted *P* < 0.01, determined using two-sided Pearson correlation tests, are indicated by asterisks. (I and J) Representative examples of molecular correspondence between LUMINAS clusters and Allen subclasses associated with superficial (I) and intermediate (J) cortical layers. Molecular correlation coefficients and the spatial distributions of the corresponding LUMINAS populations across three coronal sections are depicted. (K) Schematic representation of the approach employed to ascertain similarities in the spatial distributions of cellular populations resolved using LUMINAS and those described in the ABCA. Two-dimensional kernel density estimates (KDEs) were generated for individual LUMINAS clusters and Allen subclasses registered to the CCFv3. (L) Spatial correspondence between LUMINAS clusters and Allen subclasses, assessed using Pearson’s correlation coefficients (r) computed between their spatial density distributions. Statistical significance was assessed using a modified t-test accounting for spatial autocorrelation (SpatialPack), with Bonferroni correction across cellular population pairs. (M and N) Representative comparisons of the spatial distributions of L_C_15 and Allen subclass 007 L2/3 IT CTX (M), and L_C_20 and Allen subclass 022 L5 ET CTX (N). Spatial density estimates for LUMINAS clusters and Allen subclasses are depicted, along with their corresponding molecular (Mᵣ) and spatial (Sᵣ) correlation coefficients. (O) Schematic representation of the integration of molecular, spatial, and anatomical measures of correspondence between LUMINAS clusters and Allen subclasses. (P) Equation employed to compute an integrated correspondence score (S) from molecular (Mᵣ), spatial (Sᵣ), and anatomical (Aᵣ) correlation coefficients. Molecular, spatial, and anatomical correspondence were assigned weights of 0.40, 0.30, and 0.30, respectively. Negative correlation coefficients were set to zero prior to integration. (Q) Integrated correspondence scores between LUMINAS clusters and Allen subclasses. Putative matches are delineated by black squares. Confidence in individual subclass assignments was determined from integrated correspondence scores, the margin between the highest and second-highest scores, support across individual modalities, and assignment stability across alternative combinations of modality weights. (R) Putative correspondence between LUMINAS clusters and the 14 Allen subclasses under investigation, including microglia as a glial outgroup, as determined from the integrated correspondence scores. Correspondence scores represent relative measures of molecular, spatial, and anatomical similarity rather than probabilities of cellular identity or formal statistical significance. L_C_, LUMINAS cluster; IT, intratelencephalic; ET, extratelencephalic; CT, corticothalamic; NP, near-projecting; CTX, cortex; PIR, piriform cortex; ENTI, entorhinal cortex; DV, dorsoventral; ML, mediolateral. ns, not significant; *P* < 0.05 (*)*, P <* 0.01 (**)*, P <* 0.001 (***), and *P* < 0.0001 (****), based on adjusted P values.

As a proof of concept, we sought to derive an antibody panel to characterize the cellular composition of the adult mouse cortex. To this end, we first examined the cellular composition of the cortex using MERFISH data obtained at anteroposterior positions corresponding to those we intended to interrogate using LUMINAS (**Figures S5A-C**). Within these sections, we identified cells belonging to 20 classes, 107 subclasses, and over 200 supertypes (**Figures S5D-F**). Given that the extent to which these cellular populations could be resolved using LUMINAS would be contingent upon the number and specificity of the proteins assessed, we elected to resolve cells at the level of transcriptionally defined subclasses. By restricting our analyses to subclasses that were present within the cortex and individually comprised greater than 1% of the cells in the region under investigation, we identified 21 major cellular subclasses (**Figures S5H-J**).

Of these 21 subclasses, we elected to resolve 14 using LUMINAS, focusing largely on all glutamatergic projection neurons and GABAergic interneurons, with microglia serving as a non-neuronal outgroup. To identify proteins that could be used to distinguish these populations, we assessed scRNA-seq data corresponding to each subclass and ranked genes according to their ability to discriminate cells belonging to individual subclasses, as assessed by the area under the receiver operating characteristic curve (AUC; **Figures S5K&L**). From genes with an AUC greater than 0.85, we derived a panel of 17 molecular markers, taking into consideration their collective ability to resolve the subclasses of interest and their suitability for immunolabeling. To assess the putative resolving power of this panel, we performed linear discriminant analyses (LDA) using transcriptomic measurements of the selected markers. Using these 17 markers, we were able to assign 85.4% of cells in a held-out dataset to their corresponding subclasses (**Figure S5M**). While the extent to which individual subclasses could be resolved varied considerably, several populations, including Sst-expressing interneurons, L2/3 intratelencephalic (IT) neurons, L6 corticothalamic (CT) neurons, and microglia, were readily distinguished (**Figure S6A**). Thus, the resolving power of a putative antibody panel could be assessed computationally prior to its implementation in LUMINAS.

We subsequently employed this panel to characterize the molecular properties of cells across eight coronal sections of the anterior forebrain of the adult mouse (**Figure 5B**). Application of Callisto to single-cell protein expression data obtained from approximately one million cells resolved 37 molecularly distinct cellular populations (**Figure 5C**). To facilitate comparisons between the spatial organization of cells resolved using LUMINAS and those described in the ABCA, we registered each tissue section to the Allen Mouse Brain Common Coordinate Framework (CCFv3) using STalign (**Figures 5D, 5E, and S6B**)^60,61^. In addition to providing a common spatial framework for comparisons between the two datasets, this permitted the isolation of cells situated within anatomically defined subdivisions of the forebrain. Of the approximately one million cells profiled using LUMINAS, approximately 650,000 cells were situated within the cortical plate (CTXpl; CCFv3 structure ID 695), which were represented by 23 LUMINAS clusters (**Figures 5F&G**).

We first sought to determine the extent to which the molecular properties of the populations resolved using LUMINAS were comparable to those of the subclasses we sought to interrogate. To this end, we correlated the relative abundance of the 17 proteins assessed using LUMINAS with the relative expression of their corresponding genes across the Allen subclasses (**Figure 5H**). Interestingly, despite the differences in the molecular species assessed using the two modalities, we observed considerable similarities between the molecular profiles of several LUMINAS clusters and Allen subclasses. For example, LUMINAS clusters 9 and 15 (L_C_9 and L_C_15) exhibited molecular properties consistent with those of IT neurons situated within the piriform/entorhinal cortex and layers 2/3 of the isocortex, respectively (**Figure 5I**). Similarly, L_C_20 and L_C_23 exhibited molecular properties consistent with those of L5 extra-telencephalic (ET) and IT neurons, respectively (**Figure 5J**). Upon visualization of their spatial distributions, we find that these populations of cells occupied laminar territories largely consistent with their putative molecular identities.

Given the close association between the molecular identities of cortical neurons and their spatial organization, we reasoned that incorporating spatial information could provide an additional means of assessing correspondence between cellular populations resolved using the two modalities. We therefore employed two-dimensional kernel density estimation (KDE) to assess the spatial distributions of cells belonging to each LUMINAS cluster and Allen subclass within the common coordinate framework (**Figure 5K**). Correlation of these distributions revealed considerable similarities between populations of cells assigned to corresponding molecular identities, including L_C_15 and L2/3 IT neurons (molecular *r* = 0.62; spatial *r* = 0.72), and L_C_20 and L5 ET neurons (molecular *r* = 0.63; spatial *r* = 0.80; **Figures 5L-5N**). Interestingly, hierarchical clustering of these spatial correlations revealed groups of molecularly distinct cellular populations that occupied similar anatomical territories, corresponding broadly to the piriform cortex and the superficial, intermediate, and deep layers of the isocortex (**Figure S6E**).

While these analyses provided a means of assessing similarities in the spatial distributions of cells without imposing anatomical boundaries, we additionally sought to identify whether the representation of individual cellular populations across anatomically defined regions was comparable between the two datasets. Therefore, we quantified the regional representation of each LUMINAS cluster and Allen subclass across 47 subdivisions of the cortical plate and correlated their distributions (**Figures S6C&D**). Thus, for each LUMINAS cluster–Allen subclass pair, we obtained three measures of correspondence reflecting similarities in their molecular profiles, spatial distributions, and representation across anatomically defined regions of the cortex (**Figure 5O**).

To integrate these measures, we derived a correspondence score (*S*) comprising the weighted product of the molecular, spatial, and anatomical correlation coefficients (**Figure 5P**). Examination of the resulting correspondence matrix revealed several LUMINAS clusters that exhibited considerable similarities to individual Allen subclasses across all three measures (**Figure 5Q**). Furthermore, mixture modeling of the distribution of positive correspondence scores revealed two populations of scores, providing an empirical basis for the selection of a correspondence score threshold of 0.45 to identify putative matches (**Figures S6F&G**). Using this approach, we identified putative LUMINAS counterparts for the 14 Allen subclasses under investigation (**Figure 5R**). Interestingly, while several Allen subclasses exhibited a high degree of correspondence to individual LUMINAS clusters, other LUMINAS clusters exhibited little correspondence to the subclasses assessed. This was not entirely unexpected given that the panel was designed to resolve a subset of the cellular populations present within the cortex.

Together, these data provide a framework by which existing single-cell transcriptomic and spatial transcriptomic resources can be leveraged to inform both the design and interpretation of spatial proteomic experiments. Importantly, rather than attempting to resolve the entirety of the cellular diversity within a tissue, this approach provides a means of selecting combinations of proteins with which to interrogate predetermined cellular populations and subsequently relate these populations to an established molecular and anatomical taxonomy.

## DISCUSSION

### LUMINAS facilitates the incorporation of spatial proteomics into conventional microscopy experiments

In this study, we describe the development and application of LUMINAS, a spatial proteomic framework that permits the simultaneous interrogation of cellular identity, organization, differentiation, and intracellular signaling within neural tissue. An important consideration in the development of LUMINAS was to enable investigators to transform conventional IF experiments into spatial proteomic investigations without necessitating substantial alterations to their existing experimental infrastructure. Indeed, LUMINAS employs commercially available primary and secondary antibodies, conventional IF reagents, and widely available fluorescence microscopy platforms. With the exception of the elution buffer, which can be readily prepared using standard reagents, the reagents employed in LUMINAS are commonplace in laboratories performing IF microscopy. Furthermore, by leveraging open-source tools for image registration and cellular segmentation, and through the development of Callisto, we sought to minimize the computational barriers associated with the analysis of spatial proteomic data. Analogous to data analysis packages such as Seurat^62^ that have facilitated the widespread analysis of single-cell transcriptomic data, we envision that Callisto will provide investigators with a versatile means of interrogating spatially resolved single-cell protein expression data irrespective of the multiplex imaging modality employed to generate them.

An additional benefit of LUMINAS is the potential to reduce the financial and biological costs associated with spatial proteomics experiments. For example, the cost of the LUMINAS analyses of the embryonic forebrain described in Figure 2 was approximately $200 in consumable reagents and confocal microscope usage, with image acquisition performed over eight days and computational analyses completed within one day. These experiments afforded us the ability to interrogate the molecular properties of approximately 290,000 cells across six sections of the embryonic forebrain. Beyond the direct costs associated with immunolabeling and imaging, the ability to perform successive experiments on the same biological specimen may considerably reduce the amount of tissue necessary to address multiple experimental questions. This is particularly advantageous when employing genetically engineered mouse models, wherein complex breeding schemes often yield relatively few animals of the desired genotype. In our experience, fixed tissue specimens maintained in PBS containing 0.01% sodium azide for at least six months have remained amenable to subsequent rounds of immunolabeling (data not shown). Thus, the ability to revisit previously imaged tissue as new experimental questions arise may permit investigators to obtain considerably more biological information from individual animals, potentially reducing the size of experimental breeding colonies and the number of animals required for subsequent investigations.

### Considerations for iterative immunofluorescence of neural tissue

A critical determinant of the utility of iterative IF is the ability to effectively remove previously bound antibodies while preserving the immunoreactivity of antigens across successive rounds of immunolabeling. Under the experimental conditions employed in this study, the LUMINAS elution buffer was more effective at preserving the intensity and spatial fidelity of immunolabeling and removing residual fluorescence than previously described elution buffer formulations^9,11^ (**Figures 1 & S1**). Importantly, these comparisons were performed using relatively thick cryosections of neural tissue in the absence of the specialized blocking and imaging buffers described in the original protocols. Thus, our observations should not be interpreted as evidence that LUMINAS universally outperforms these methodologies when implemented in their entirety or in the tissue preparations for which they were originally optimized. Nevertheless, the ability to achieve effective antibody elution and preserve immunoreactivity under conventional IF conditions are particularly advantageous for investigators seeking to extend the molecular resolution of existing microscopy experiments.

Despite these advantages, several considerations warrant attention when designing LUMINAS experiments. As with conventional IF, the quality of the resulting data is contingent upon the specificity and sensitivity of individual antibodies. We therefore encourage investigators to establish the minimum effective concentrations of antibodies prior to their incorporation into multiplex immunolabeling panels. Furthermore, differences in antibody–antigen interactions and the susceptibility of individual epitopes to repeated exposure to the elution buffer require careful consideration of the sequence in which proteins are visualized. Antibodies that exhibit incomplete elution may preclude the subsequent use of the corresponding fluorescence channel or antibody host species, thereby reducing the multiplexing capacity of an experiment. However, with appropriate experimental planning, the persistence of fluorescence can also be leveraged to retain information regarding the spatial distribution of individual proteins across successive rounds of imaging. Indeed, we demonstrate that fluorescence associated with tyramide signal amplification is largely retained following incubation in the LUMINAS elution buffer (**Figure S2**). Thus, the sequence of immunolabeling, the concentrations of individual antibodies, and the allocation of fluorescence channels should be tailored to the biological questions under investigation. Although these considerations may necessitate preliminary optimization, the versatility afforded by using conventional antibodies permits investigators to modify individual components of an immunolabeling panel without needing substantial changes to the overall experimental workflow.

### Spatial proteomic interrogation of developmental processes in the nervous system

The development of the mammalian nervous system is orchestrated, in part, by the spatially and temporally regulated expression of transcription factors that confer regional identities upon neural progenitors and govern their subsequent differentiation. Using a panel comprising only 14 transcription factors, we were able to resolve aspects of neuronal differentiation at scale within the embryonic forebrain, most notably the emergence of putative striatal neuronal populations from progenitors within the ganglionic eminences and divergent developmental trajectories within the prethalamus (**Figures 2 & S2**). Although our antibody panel was less informative of neuronal differentiation within the dorsal thalamus and cerebral cortex, these observations highlight the utility of LUMINAS in simultaneously interrogating developmental processes across anatomically and molecularly distinct regions of the nervous system.

Importantly, the spatial organization of cells along developmental trajectories inferred independently of their anatomical positions was consistent with known patterns of neuronal differentiation. While these analyses cannot establish definitive lineage relationships, they illustrate how spatial protein expression data can provide insight into the molecular transitions that accompany cellular differentiation. Thus, exhaustive interrogation of the proteome may not be necessary to resolve complex developmental processes. Rather, the selection of biologically informative subproteomes, coupled with the ability to progressively expand molecular measurements within the same tissue, provides investigators with a means of interrogating developmental processes with relatively modest experimental resources.

### Spatial proteomic interrogation of aberrant cellular differentiation and intracellular signaling

Beyond resolving developmental processes under physiological conditions, our observations in the developing white matter demonstrate the utility of LUMINAS in simultaneously interrogating disease-associated alterations in cellular composition, differentiation, and intracellular signaling (**Figures 3 & S3**). Children with neurofibromatosis type 1 exhibit considerable alterations in white matter microstructure, including within the corpus callosum, and recent investigations in mice have implicated dysregulated OPC proliferation, differentiation, and activity-dependent oligodendroglial plasticity in the neurological manifestations of NF1^63–65^. Consistent with these observations, we observed an expansion of OPCs and an overrepresentation of cells occupying earlier states of oligodendrocyte differentiation following the loss of *Nf1*. By incorporating phosphorylated proteins into our antibody panel, we were additionally able to identify alterations in intracellular signaling associated with *Nf1* loss were not uniform across the oligodendrocyte lineage but varied as a function of differentiation state. Of further interest was the expansion of astrocytic populations, which may, in part, reflect Cre-mediated recombination in Olig2-expressing progenitors that contribute to astrocyte development^66,67^.

We additionally observed an expansion of a molecularly distinct population (Unk) whose identity could not be ascertained using our antibody panel. Whether these cells constitute vascular-associated populations, fibroblasts, or other cellular constituents of the white matter warrants further investigation. Together, these observations illustrate how the incorporation of signaling-associated proteins into spatial proteomic investigations can provide insight into the cellular and developmental contexts in which molecular perturbations associated with neurological disorders manifest, while simultaneously revealing alterations in cellular populations not initially anticipated by investigators.

### Spatial proteomic interrogation of retinal pathology associated with optic pathway gliomas

Our analyses of retinal wholemounts from OPG mice with gliomas of the optic pathway further illustrate the ability of LUMINAS to resolve the cellular complexity of disease-associated phenotypes (Figures 4 and S4). Children with NF1-associated OPGs frequently exhibit thinning of the retinal nerve fiber and ganglion cell layers, while abnormalities in the retinal vasculature, including increased vascular tortuosity and supernumerary vessels at the optic disc, have been described in individuals with NF1^68–70^. Of particular interest in our study was the observation that alterations in RGC abundance were not uniform across molecularly defined RGC families and recapitulated the differential susceptibility of these populations to degeneration following optic nerve crush^57^. In addition to alterations in RGC composition, our analyses revealed an expansion of retinal astrocytes and an increase in retinal vascular volume, particularly in the vicinity of the optic disc. Interestingly, each of these cellular populations shares an intimate anatomical relationship with the optic nerve, through which RGC axons exit the retina and from which astrocytes and the developing retinal vasculature enter the retina. Given the critical role of astrocytes in establishing the angiogenic template that governs retinal vascular patterning^71^, it is possible that the vascular abnormalities observed in these mice arise, in part, from the consequences of *Nf1* loss within the glial lineage, rather than solely as a consequence of gliomagenesis. Together, these observations underscore the discovery potential of spatial proteomic approaches, wherein the simultaneous interrogation of neuronal, glial, and vascular populations can reveal previously underappreciated aspects of disease pathology and provide insight into the potential cellular interactions that underlie them.

### Integration of spatial proteomics with established brain cell atlases

A fundamental objective of the BRAIN Initiative is to establish a comprehensive taxonomy of cellular populations within the mammalian nervous system through the integration of molecular, anatomical, and functional information. Considerable progress toward this objective has been made through the generation of transcriptomic and spatial cell atlases, including the Allen Brain Cell Atlas (ABCA), which provides an invaluable resource for interrogating the molecular properties and anatomical organization of cellular populations throughout the mouse brain^1,59^. Our observations demonstrate how these resources can be leveraged to prospectively design spatial proteomic experiments with the objective of resolving specific cellular populations (**Figures 5, S5, & S6**). Indeed, through the interrogation of transcriptomic and spatial datasets, we derived a panel of only 17 molecular markers with which to discriminate 14 of the 21 predominant cellular subclasses within the cortical regions under investigation. The application of this panel to coronal sections of the anterior forebrain afforded us the ability to characterize the molecular properties of approximately one million cells and resolve cellular populations exhibiting considerable similarities to transcriptomically defined subclasses, including glutamatergic neurons occupying distinct cortical laminae, several subclasses of GABAergic interneurons, and microglia.

Importantly, correspondence between cellular populations resolved using LUMINAS and those described in the ABCA could be identified not only from their molecular properties but also from their spatial organization and relative representation across anatomical subdivisions of the cortex. Incorporation of spatial information provided complementary evidence of cellular identity in instances where molecular correlations alone were modest (**Figure 5**). This is particularly pertinent given that the expression of individual genes and their corresponding proteins need not be concordant, and that a targeted repertoire of proteins may not fully capture the molecular features that distinguish closely related transcriptomic subclasses. Accordingly, we did not observe a one-to-one correspondence between all cellular populations resolved using LUMINAS and the Allen subclasses under investigation, i.e. 004 L6 IT & 006 L4/5 IT mapping to L_c_25 (**Figure 5R**). This may reflect differences in the molecular resolution afforded by the two modalities, the repertoire of proteins selected for our analyses, or biological differences between transcriptionally and proteomically defined cellular states. Nevertheless, the ability to register spatial proteomic data to a common anatomical framework and integrate multiple measures of cellular correspondence provides a means of assigning putative cellular identities without relying exclusively on the expression of individual molecular markers.

Given the considerable differences in cellular composition across anatomical regions of the nervous system, we envision that this framework can be employed to derive antibody panels tailored to the molecular heterogeneity of individual brain regions. Such an approach would be particularly advantageous when investigating poorly characterized regions of the nervous system, wherein conventional markers of cellular identity may not adequately discriminate the cellular populations described in existing transcriptomic atlases. Conversely, the ability to interrogate the protein composition, subcellular architecture, and intracellular signaling properties of these populations presents an opportunity to expand upon existing cell atlases by incorporating molecular features that are not directly accessible through transcriptomic measurements. Thus, LUMINAS provides a means by which individual investigators can both leverage and contribute to the broader objectives of the BRAIN Initiative while addressing biological questions pertinent to their own experimental investigations.

## CONCLUSION

Together, our observations demonstrate the utility of LUMINAS in interrogating the molecular and spatial complexity of the nervous system, from the specification of neuronal populations during development to the cellular and molecular perturbations that accompany neurological disease. Rather than necessitating dedicated spatial proteomic experiments, LUMINAS affords investigators the opportunity to progressively expand the molecular resolution of conventional microscopy experiments through the interrogation of biologically informative subproteomes. We envision that the accessibility and flexibility of LUMINAS, coupled with the wealth of molecular and anatomical information accessible through existing brain cell atlases, will facilitate the broader incorporation of spatial proteomics into experimental neuroscience. In doing so, we hope that LUMINAS will not only expand the molecular resolution with which investigators examine biological phenomena but also expand the repertoire of biological questions that can be addressed within individual experiments.

## RESOURCE AVAILABILITY

### Lead contact

Further information and requests for resources and reagents should be directed to and will be fulfilled by the lead contact, Shane P. D’Souza, PhD.

### Materials availability

This study did not generate new unique reagents. A detailed protocol for LUMINAS, including the preparation of the antibody elution buffer, is available through protocols.io (https://doi.org/10.17504/protocols.io.36wgq29z3gk5/v1).

### Data and code availability

- The data generated in this study will be made publicly available through Mendeley ().
- All original code, including Callisto and the image processing and computational analysis workflows employed in this study, will be made publicly available through GitHub ().
- Any additional information required to reanalyze the data reported in this paper is available from the lead contact upon request.

## STAR METHODS

### Key resources table

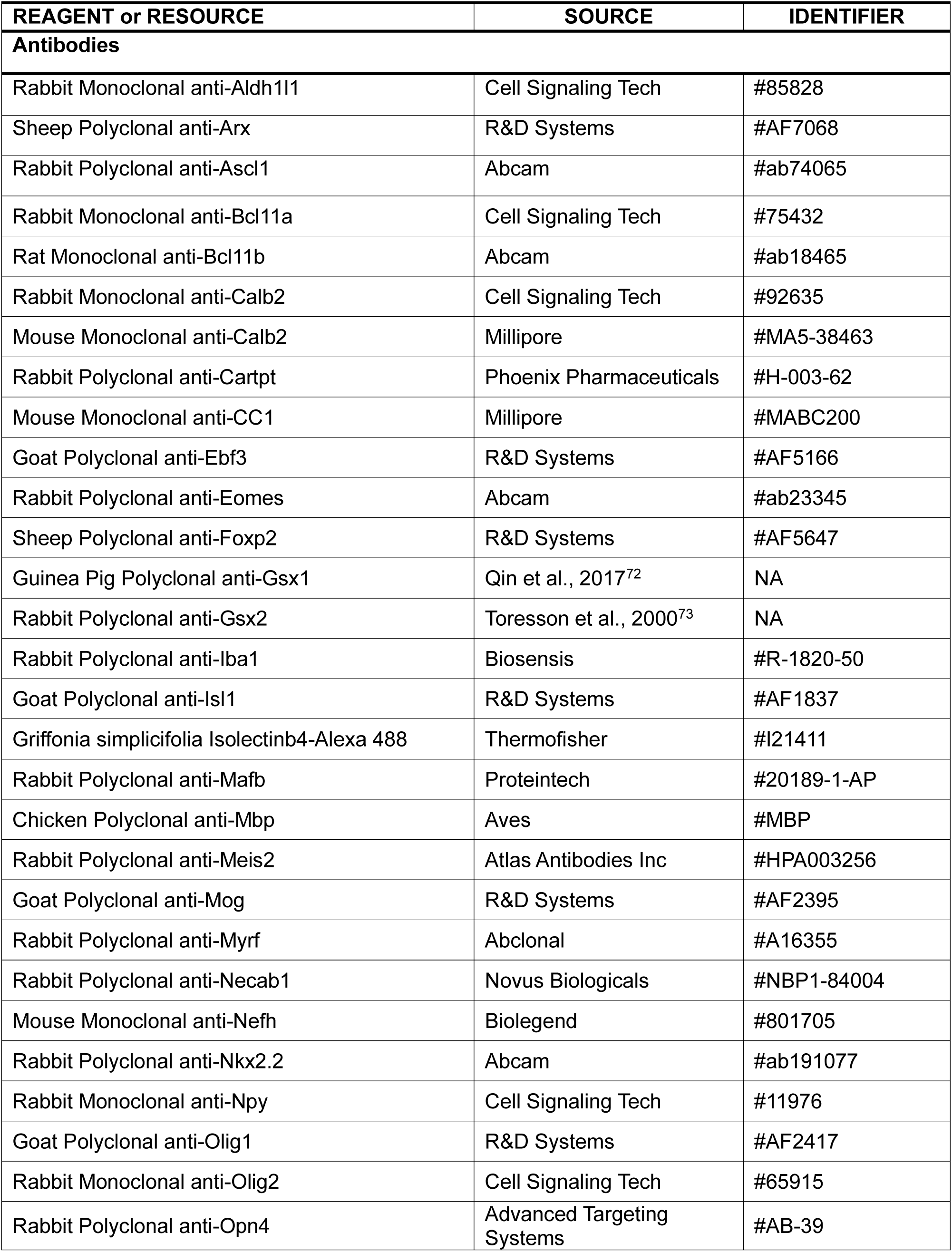
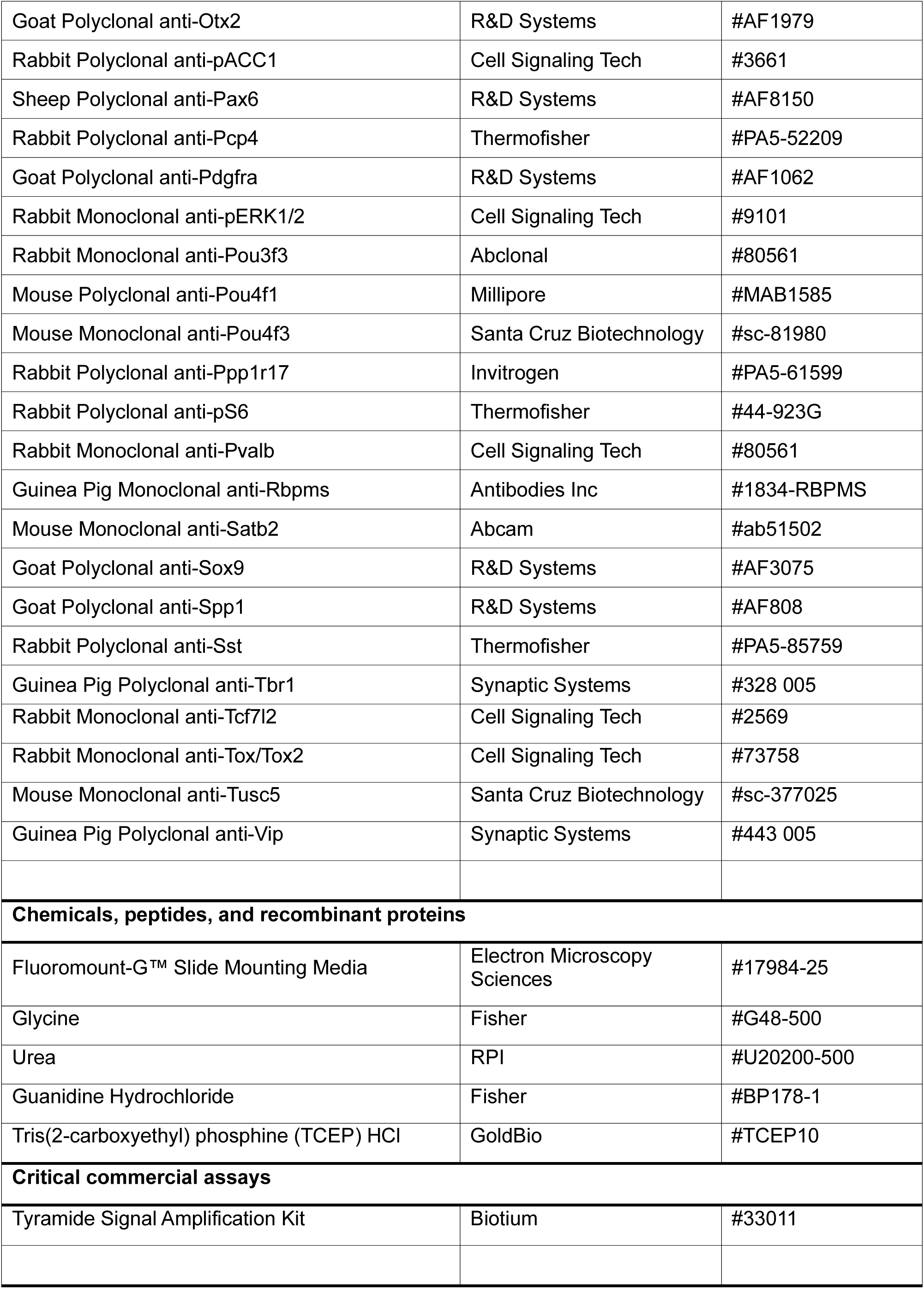
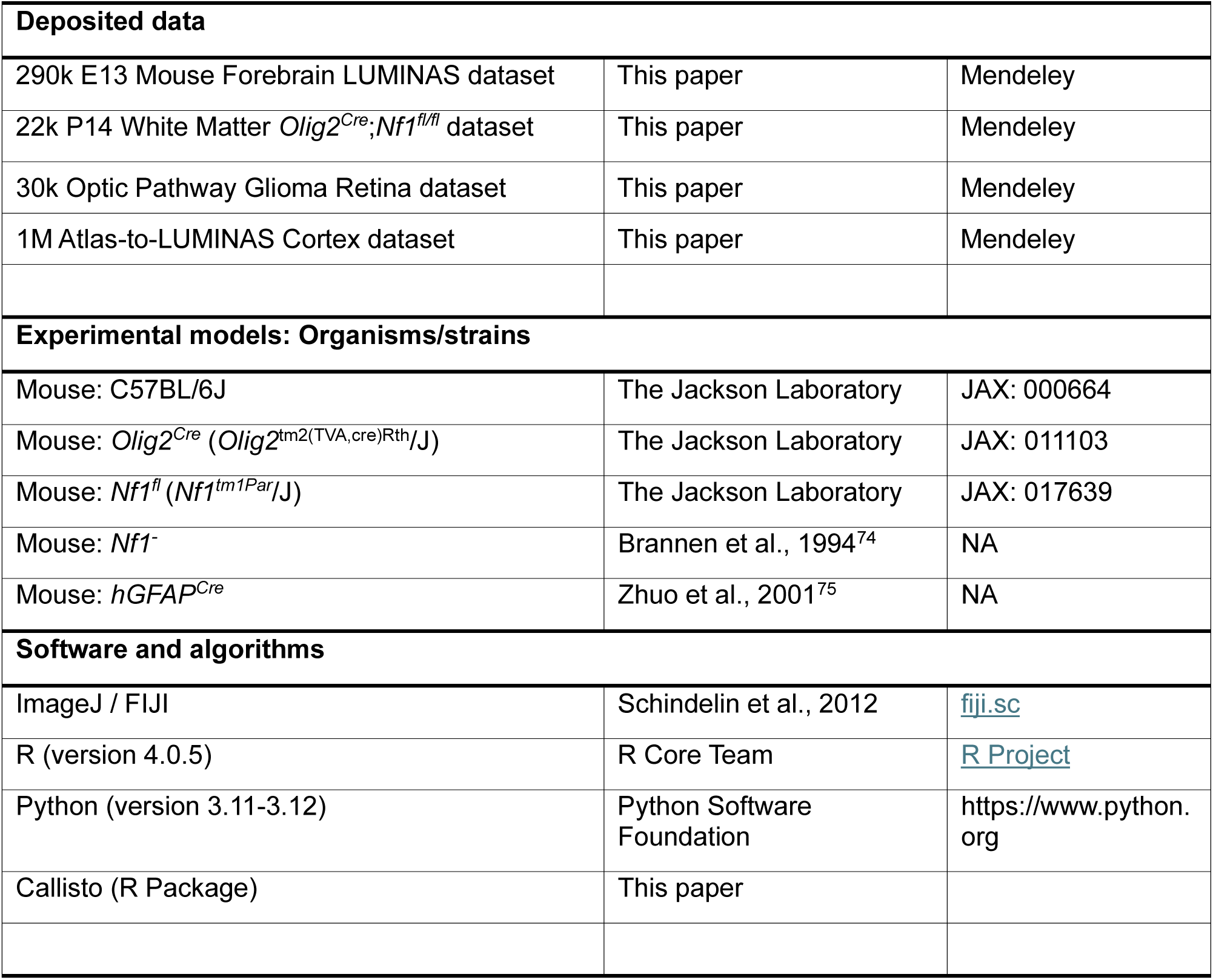

| **REAGENT or RESOURCE** | **SOURCE** | **IDENTIFIER** |
|---|---|---|
| **Antibodies** |  |  |
| Rabbit Monoclonal anti-Aldh1l1 | Cell Signaling Tech | #85828 |
| Sheep Polyclonal anti-Arx | R&D Systems | #AF7068 |
| Rabbit Polyclonal anti-Ascl1 | Abcam | #ab74065 |
| Rabbit Monoclonal anti-Bcl11a | Cell Signaling Tech | #75432 |
| Rat Monoclonal anti-Bcl11b | Abcam | #ab18465 |
| Rabbit Monoclonal anti-Calb2 | Cell Signaling Tech | #92635 |
| Mouse Monoclonal anti-Calb2 | Millipore | #MA5-38463 |
| Rabbit Polyclonal anti-Cartpt | Phoenix Pharmaceuticals | #H-003-62 |
| Mouse Monoclonal anti-CC1 | Millipore | #MABC200 |
| Goat Polyclonal anti-Ebf3 | R&D Systems | #AF5166 |
| Rabbit Polyclonal anti-Eomes | Abcam | #ab23345 |
| Sheep Polyclonal anti-Foxp2 | R&D Systems | #AF5647 |
| Guinea Pig Polyclonal anti-Gsx1 | Qin et al., 2017<sup>72</sup> | NA |
| Rabbit Polyclonal anti-Gsx2 | Toresson et al., 2000<sup>73</sup> | NA |
| Rabbit Polyclonal anti-Iba1 | Biosensis | #R-1820-50 |
| Goat Polyclonal anti-Isl1 | R&D Systems | #AF1837 |
| Griffonia simplicifolia Isolectinb4-Alexa 488 | Thermofisher | #I21411 |
| Rabbit Polyclonal anti-Mafb | Proteintech | #20189-1-AP |
| Chicken Polyclonal anti-Mbp | Aves | #MBP |
| Rabbit Polyclonal anti-Meis2 | Atlas Antibodies Inc | #HPA003256 |
| Goat Polyclonal anti-Mog | R&D Systems | #AF2395 |
| Rabbit Polyclonal anti-Myrf | Abclonal | #A16355 |
| Rabbit Polyclonal anti-Necab1 | Novus Biologicals | #NBP1-84004 |
| Mouse Monoclonal anti-Nefh | Biolegend | #801705 |
| Rabbit Polyclonal anti-Nkx2.2 | Abcam | #ab191077 |
| Rabbit Monoclonal anti-Npy | Cell Signaling Tech | #11976 |
| Goat Polyclonal anti-Olig1 | R&D Systems | #AF2417 |
| Rabbit Monoclonal anti-Olig2 | Cell Signaling Tech | #65915 |
| Rabbit Polyclonal anti-Opn4 | Advanced Targeting Systems | #AB-39 |
| Goat Polyclonal anti-Otx2 | R&D Systems | #AF1979 |
| Rabbit Polyclonal anti-pACC1 | Cell Signaling Tech | #3661 |
| Sheep Polyclonal anti-Pax6 | R&D Systems | #AF8150 |
| Rabbit Polyclonal anti-Pcp4 | Thermofisher | #PA5-52209 |
| Goat Polyclonal anti-Pdgfra | R&D Systems | #AF1062 |
| Rabbit Monoclonal anti-pERK1/2 | Cell Signaling Tech | #9101 |
| Rabbit Monoclonal anti-Pou3f3 | Abclonal | #80561 |
| Mouse Polyclonal anti-Pou4f1 | Millipore | #MAB1585 |
| Mouse Monoclonal anti-Pou4f3 | Santa Cruz Biotechnology | #sc-81980 |
| Rabbit Polyclonal anti-Ppp1r17 | Invitrogen | #PA5-61599 |
| Rabbit Polyclonal anti-pS6 | Thermofisher | #44-923G |
| Rabbit Monoclonal anti-Pvalb | Cell Signaling Tech | #80561 |
| Guinea Pig Monoclonal anti-Rbpms | Antibodies Inc | #1834-RBPMS |
| Mouse Monoclonal anti-Satb2 | Abcam | #ab51502 |
| Goat Polyclonal anti-Sox9 | R&D Systems | #AF3075 |
| Goat Polyclonal anti-Spp1 | R&D Systems | #AF808 |
| Rabbit Polyclonal anti-Sst | Thermofisher | #PA5-85759 |
| Guinea Pig Polyclonal anti-Tbr1 | Synaptic Systems | #328 005 |
| Rabbit Monoclonal anti-Tcf7l2 | Cell Signaling Tech | #2569 |
| Rabbit Monoclonal anti-Tox/Tox2 | Cell Signaling Tech | #73758 |
| Mouse Monoclonal anti-Tusc5 | Santa Cruz Biotechnology | #sc-377025 |
| Guinea Pig Polyclonal anti-Vip | Synaptic Systems | #443 005 |
| **Chemicals, peptides, and recombinant proteins** |  |  |
| Fluoromount-G™ Slide Mounting Media | Electron Microscopy Sciences | #17984-25 |
| Glycine | Fisher | #G48-500 |
| Urea | RPI | #U20200-500 |
| Guanidine Hydrochloride | Fisher | #BP178-1 |
| Tris(2-carboxyethyl) phosphine (TCEP) HCl | GoldBio | #TCEP10 |
| **Critical commercial assays** |  |  |
| Tyramide Signal Amplification Kit | Biotium | #33011 |
| **Deposited data** |  |  |
| 290k E13 Mouse Forebrain LUMINAS dataset | This paper | Mendeley |
| 22k P14 White Matter *Olig2<sup>Cre</sup>*;*Nf1<sup>fl/fl</sup>* dataset | This paper | Mendeley |
| 30k Optic Pathway Glioma Retina dataset | This paper | Mendeley |
| 1M Atlas-to-LUMINAS Cortex dataset | This paper | Mendeley |
| **Experimental models: Organisms/strains** |  |  |
| Mouse: C57BL/6J | The Jackson Laboratory | JAX: 000664 |
| Mouse: *Olig2<sup>Cre</sup>* (*Olig2*<sup>tm2(TVA,cre)Rth</sup>/J) | The Jackson Laboratory | JAX: 011103 |
| Mouse: *Nf1<sup>fl</sup>* (*Nf1<sup>tm1Par</sup>*/J) | The Jackson Laboratory | JAX: 017639 |
| Mouse: *Nf1<sup>-</sup>* | Brannen et al., 1994<sup>74</sup> | NA |
| Mouse: *hGFAP<sup>Cre</sup>* | Zhuo et al., 2001<sup>75</sup> | NA |
| **Software and algorithms** |  |  |
| ImageJ / FIJI | Schindelin et al., 2012 | fiji.sc |
| R (version 4.0.5) | R Core Team | R Project |
| Python (version 3.11-3.12) | Python Software Foundation | https://www.python.org |
| Callisto (R Package) | This paper |  |

### Animals

C57BL/6 mice employed for analyses of the embryonic forebrain and mice employed for analyses of conditional *Nf1* loss in the developing white matter were bred and housed at Cincinnati Children’s Hospital Medical Center (CCHMC). All animal procedures at CCHMC were performed under IACUC protocol 2026-0058 and 2025-0007. Mice were group housed by sex (up to four per cage) in standard shoebox cages on a 14/10 h light/dark cycle with *ad libitum* access to food and water. For analyses of the developing forebrain, timed pregnancies were established using C57BL/6 mice, and embryos were collected at embryonic day 13 (E13).

To assess the consequences of *Nf1* loss on the cellular composition of the developing white matter, mice carrying a floxed allele of *Nf1* (*Nf1*^flx/flx^) were crossed with Olig2-Cre mice (*Olig2*^tm2(TVA,cre)Rth/J^; The Jackson Laboratory, stock no. 011103^76^ to generate Olig2^Cre^;*Nf1*^flx/flx^ conditional knockout mice. Conditional knockout mice and their corresponding littermate controls were analyzed at postnatal day 14 (P14).

*Nf1*-OPG (*hGFAP^Cre^*; *Nf1*^flx/−^) mice and their corresponding controls employed for analyses of retinal cellular composition were bred and housed at Stanford University under IACUC protocol 30550. LUMINAS was performed on retinal wholemounts obtained from two mice per genotype, with additional analyses of retinal ganglion cell and astrocyte abundance performed in a larger cohort of mice.

All experiments described in this study were performed in accordance with the National Institutes of Health Guidelines for the Care and Use of Laboratory Animals.

### LUMINAS iterative immunofluorescence

LUMINAS was performed using successive rounds of conventional indirect IF, confocal microscopy, and antibody elution. A detailed protocol is available through protocols.io^10^. During each round of immunolabeling, up to three proteins were visualized using primary antibodies raised in distinct host species and their corresponding fluorophore-conjugated secondary antibodies. Fluorescence associated with a nuclear counterstain was additionally acquired during each round of imaging to facilitate subsequent image registration.

Slide-mounted frozen tissue sections were thawed on a slide warmer for at least 5 min, and a hydrophobic barrier was delineated around the tissue. Sections were permeabilized in phosphate-buffered saline (PBS) containing 0.5% Triton X-100 (PBST) for 40 min and subsequently incubated in blocking buffer comprising 10% normal serum corresponding to the host species of the secondary antibodies in 0.5% PBST for 40–60 min at room temperature (RT). Primary antibodies were diluted in blocking buffer and incubated with the tissue overnight at RT or, where necessary to minimize nonspecific immunolabeling, at 4°C.

Following incubation with primary antibodies, sections were washed four times in PBS and incubated in 0.5% PBST for 20 min. Fluorophore-conjugated secondary antibodies were diluted 1:750 and applied to the tissue. Sections were incubated with secondary antibodies for 1 h at RT, whereas retinal wholemounts were incubated overnight at 4°C. Tissue was subsequently washed four to five times in PBS and coverslipped. Fluorescence images were acquired between 30 min and 4–6 h following coverslipping. Unlike previously described implementations of 4i, LUMINAS did not employ maleimide-mediated blocking or specialized imaging buffers, permitting its implementation as an extension of conventional IF experiments^9,11^.

### Organization of antibody panels

Prior to performing LUMINAS, individual primary antibodies were assessed to determine the minimum concentrations necessary to obtain specific and sufficiently robust immunolabeling. Antibodies requiring relatively high working concentrations and antibodies recognizing antigens that were more difficult to visualize, including several transcription factors, were preferentially employed during earlier rounds of immunolabeling. Antibodies exhibiting robust immunoreactivity at relatively low working concentrations, including those against several neuropeptides, were employed during later rounds.

The fluorophores associated with species-specific secondary antibodies were rotated across successive rounds of immunolabeling to facilitate the identification of residual immunoreactivity associated with incomplete antibody elution. The identities, dilutions, and sequences of antibodies employed in individual LUMINAS experiments are provided in **Table S2**.

### Preparation of the LUMINAS elution buffer

The elution buffer employed in LUMINAS was adapted from previously described formulations for iterative indirect immunofluorescence imaging^7,9,11^ (4i). The LUMINAS elution buffer comprised 0.64 M glycine, 3 M urea, 3 M guanidinium hydrochloride, and 70 mM tris(2-carboxyethyl)phosphine hydrochloride (TCEP-HCl), adjusted to pH 3.0. To prepare 100 mL of elution buffer, 4.85 g glycine, 18.02 g urea, and 28.66 g guanidinium hydrochloride were dissolved in approximately 80 mL of double-distilled water under continuous magnetic stirring. Following dissolution, 2 g TCEP-HCl was added, and the solution was gently stirred in a capped container to minimize exposure to air. The pH was adjusted using 6–10 N HCl, and the volume was brought to 100 mL using double-distilled water. The resulting buffer was stored at 4°C for up to 3 months.

The compositions of the LUMINAS elution buffer and previously described 4i elution buffers are provided in **Table S1**.

### Antibody elution and successive rounds of immunolabeling

Following image acquisition, slides were immersed in PBS in glass Coplin jars and gently agitated at RT until the coverslips had detached from the tissue (approximately 15–60 min). Excess PBS outside the hydrophobic barrier was removed, and slides were transferred to an adjustable-speed rocker.

For antibody elution, tissue sections were subjected to three successive 10 min incubations in the LUMINAS elution buffer (280 µL per slide per incubation) at RT under gentle agitation. Fresh elution buffer was employed for each incubation, and tissue sections remained uncovered throughout the elution procedure. For retinal wholemounts, the duration of individual incubations was extended to 30–45 min, depending on the antibodies being eluted. Following antibody elution, tissue was washed three times in PBS for 5–15 min per wash and subsequently subjected to additional rounds of permeabilization, blocking, immunolabeling, and fluorescence microscopy as described above.

Tyramide signal amplification was employed for the visualization of Ascl1 in sections of the embryonic forebrain /developing white matter as previously described^77^ using the Tyramide Amplification Kit with HRP Streptavidin and CF® Dyes (Biotium, #33011).

### Fluorescence microscopy

Fluorescence images were acquired using a Nikon AxR confocal microscope operated using NIS-Elements software. During the initial round of imaging, the XYZ positions of individual tissue sections or regions of interest were recorded using the multipoint functionality of the ND Acquisition module. Images encompassing large regions of tissue were obtained by tiled acquisition of optical z-stacks. The axial range and step size were selected according to the thickness of the tissue and the spatial resolution required for individual experiments. For brain sections of 40 µm thickness, an axial range of approximately 35 µm was typically employed. Acquisition parameters and stage coordinates were retained for subsequent rounds of imaging. To facilitate the reacquisition of corresponding regions of tissue, the position of the initial field of view was manually aligned to that acquired during the preceding round of imaging, and the resulting XYZ offsets were applied to the remaining multipoint positions. The correspondence between fields of view was verified prior to image acquisition. Residual differences in tissue position, orientation, and morphology were subsequently corrected computationally, as described below.

### Comparison of antibody elution buffers

To assess the efficacy of antibody elution and the fidelity of successive rounds of immunolabeling, coronal sections of the mouse brain (40 µm, *n* = 3 – 6 sections) were subjected to three successive rounds of immunolabeling for Mbp, Mog, and Npy. Following each round of immunolabeling, tissue was incubated in one of three elution buffers: two previously described 4i elution buffers (Kramer et al., and Hsu et al.,) or the LUMINAS elution buffer. The composition of each buffer and the corresponding incubation conditions are provided in Table S1. Fluorescence images of the same regions of tissue were acquired prior to and following each round of elution.

For each of the 12 images included in these analyses, the mean pixel fluorescence intensity associated with individual proteins was computed for each round of staining and elution. To account for differences in the initial fluorescence intensities between experimental conditions, measurements were normalized to the mean fluorescence intensity associated with the initial round of immunolabeling for the corresponding protein and elution buffer.

The spatial fidelity of successive rounds of immunolabeling was assessed by computing Pearson’s correlation coefficients between pixel fluorescence intensities across all pairwise combinations of the three staining rounds.

### Quantification of elution efficiency and signal-to-background ratios

To assess the efficacy of antibody elution within regions of tissue exhibiting immunoreactivity for individual proteins, fluorescence masks were generated independently for each protein and image using fluorescence intensities obtained during the initial round of immunolabeling. Pixels with fluorescence intensities at or above the 80th percentile were designated as signal pixels, whereas the remaining pixels were designated as background pixels. These masks were subsequently applied to the corresponding registered images acquired across all rounds of staining and elution.

Background-corrected fluorescence intensities were computed by subtracting the mean fluorescence intensity of background pixels from that of signal pixels. For each staining and elution cycle, elution efficiency was computed as the percentage reduction in background-corrected fluorescence intensity following elution, relative to that obtained immediately prior to elution using the following equation:

Let *i* denote the image, *p* denotes the protein, *k* denotes the staining–elution cycle, *S* and *B* denote mean signal and background fluorescence intensities, and *s* and *e* denote staining and elution, respectively.

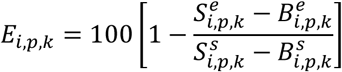

Signal-to-background ratios (SBRs) were computed independently for each protein, image, and imaging round by dividing the mean fluorescence intensity of signal pixels by that of background pixels, according to:

Let *r* denote the imaging round.

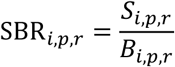

### Image registration

Images acquired across successive rounds of immunolabeling were registered using fluorescence associated with the nuclear counterstain. Image registration was performed in Python using the Insight Toolkit (ITK) implementation of elastix78. Nuclear fluorescence intensities were normalized using the 1st and 99.8th percentiles of pixel intensities prior to registration.

To accommodate progressive alterations in tissue morphology across successive rounds of immunolabeling, images were registered sequentially, with the registered nuclear fluorescence image from the preceding round serving as the fixed image for registration of the subsequent round. Registration comprised successive rigid, affine, and B-spline transformations using advanced Mattes mutual information as the similarity metric, four resolution levels, a maximum of 500 iterations per resolution, and a final B-spline grid spacing of 150 µm. Transformations derived from the registration of nuclear fluorescence images were subsequently applied to the corresponding protein-associated fluorescence images.

To improve registration of images exhibiting considerable translational or rotational displacement, we additionally implemented a preliminary rigid alignment procedure using phase cross-correlation and normalized cross-correlation (NCC). Candidate rotations were evaluated between −8° and +8° at increments of 2°, with corresponding translations estimated using phase cross-correlation. Candidate transformations were refined by maximizing NCC within overlapping regions of tissue. Transformations were retained if they encompassed at least 65% of the reference tissue mask and improved NCC by at least 0.005 prior to elastix registration.

For registration of volumetric fluorescence images, an adaptation of this workflow was employed in which registration was performed on three-dimensional nuclear fluorescence volumes, and the resulting transformations were applied to the corresponding fluorescence volumes associated with individual proteins. Preliminary rigid alignment was performed using maximum intensity projections. For sections of the embryonic forebrain exhibiting considerable distortions across successive rounds of immunolabeling, an additional preliminary affine transformation was performed in FIJI prior to registration using elastix (Affine_Pre_Elastix.ijm).

### Assessment of image registration

The fidelity of image registration was assessed by computing NCC between nuclear fluorescence images prior to and following registration. NCC was computed within a mask derived from pixels with normalized fluorescence intensities greater than 0.05 in the fixed nuclear fluorescence image. For volumetric images, NCC was assessed using two-dimensional projections of the corresponding nuclear fluorescence volumes. Images exhibiting poor registration were identified based on NCC values and visual inspection of the spatial correspondence of nuclear fluorescence.

### Cellular segmentation

To facilitate the segmentation of individual nuclei, fluorescence images associated with the nuclear counterstain acquired across multiple rounds of immunolabeling were isolated from registered LUMINAS images in FIJI and subjected to maximum intensity projection. The resulting images were subjected to contrast-limited adaptive histogram equalization (CLAHE; block size = 127 pixels, histogram bins = 256, maximum slope = 3).

Cellular segmentation was performed using Cellpose-SAM79 (cpsam) on the resulting single-channel nuclear fluorescence images (https://github.com/MouseLand/cellpose). Fluorescence intensities were normalized using the 5th and 100th percentiles of pixel intensities. Unless otherwise indicated, segmentation was performed using an estimated object diameter of 12.5 pixels, a flow threshold of 1.5, and a cell probability threshold of −6. Masks corresponding to individual nuclei were exported as polygonal regions of interest (ROIs) for subsequent fluorescence quantification.

### Extraction of single-cell protein expression profiles

To ascertain the abundance of individual proteins associated with each segmented cell, fluorescence channels corresponding to individual proteins were isolated from registered LUMINAS images and subjected to rolling-ball background subtraction (radius = 150 pixels) in FIJI. Polygonal ROIs derived from cellular segmentation were applied to the background-subtracted fluorescence images, and the mean pixel fluorescence intensity associated with each protein was computed for each ROI using a custom ImageJ macro.

ROI areas and centroid coordinates were additionally extracted and associated with the corresponding fluorescence measurements. Measurements were imported into R and organized into a matrix comprising individual cells by protein-associated fluorescence intensities (cell x protein). Cell identifiers, image identifiers, spatial coordinates, ROI areas, and associated experimental metadata were retained for subsequent analyses. Where applicable, measurements of zero fluorescence intensity were designated as missing values, and cells with incomplete protein expression profiles were excluded.

### Single-cell protein expression analysis using Callisto

Single-cell protein expression data were analyzed using Callisto, a computational workflow implemented in R. Unless otherwise indicated, fluorescence intensities were transformed using log(1+x), followed by robust scaling of individual proteins. Robust scaling was performed by subtracting the median fluorescence intensity and dividing by the median absolute deviation (MAD) of the corresponding protein across cells, as follows:

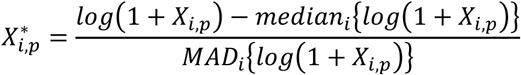

Where *X_ip_* denotes the fluorescence intensity associated with protein *p* in cell *i*.

Principal component analysis (PCA) was performed on the transformed and scaled protein expression matrix without additional centering or scaling. To mitigate variation associated with individual tissue sections or images, principal component scores were harmonized using Harmony80, with image identity (ImageID) included as the batch variable.

A k-nearest-neighbor (kNN) graph was constructed from the harmonized principal component scores using Euclidean distances implemented in RANN. Self-neighbors and duplicate edges were removed to generate an undirected, unweighted graph, on which Louvain community detection was performed using igraph81. Uniform manifold approximation and projection (UMAP)82 was performed on the harmonized principal component scores using uwot and a correlation distance metric. The number of principal components retained, number of nearest neighbors, and resolution employed for Louvain clustering were selected independently for individual datasets.

### Molecular characterization of cellular populations

To identify proteins enriched within individual cellular populations, fluorescence intensities associated with each protein were compared between cells belonging to a given cluster and all remaining cells using Wilcoxon rank-sum tests. The discriminability of individual proteins was additionally assessed by computing the area under the receiver operating characteristic curve (AUC) from the corresponding rank statistics. Fold changes were computed from mean fluorescence intensities using a pseudocount of 1, and *P* values were adjusted for multiple comparisons using the Benjamini–Hochberg procedure.

Cellular populations were assigned putative identities based on combinations of enriched proteins and their spatial organization within the tissue. To assess molecular relationships between cellular populations in the embryonic forebrain, cluster centroids were computed from the harmonized principal component scores. Hierarchical clustering was subsequently performed on the Euclidean distances between cluster centroids using Ward’s minimum variance method (ward.D2).

### Isolation of anatomically defined cellular populations

For analyses restricted to individual anatomical subdivisions of the forebrain, regions of interest were manually delineated in FIJI and imported into R using RImageJROI. Polygon coordinates were converted to the coordinate system of the single-cell fluorescence measurements, and cells situated within each anatomical region were identified using point-in-polygon analyses implemented in the R package sp.

Where indicated, isolated cellular populations were subjected to additional dimensionality reduction, harmonization, and graph-based clustering using Callisto.

### Pseudotemporal analyses

Pseudotemporal analyses were performed using Slingshot83, implemented through Callisto, to infer changes in protein expression associated with cellular differentiation. Cells belonging to individual anatomical regions or molecularly defined cellular populations were isolated from the corresponding LUMINAS datasets. Populations exhibiting molecular properties characteristic of neural or glial progenitors were designated as the origin of the inferred trajectories. To mitigate the influence of isolated cells and disconnected populations on trajectory inference, density-based spatial clustering of applications with noise (DBSCAN) was performed on the UMAP coordinates of the selected cells. For analyses of the embryonic forebrain, the largest non-noise DBSCAN component was retained, employing a neighborhood radius (ε) of 0.35 - 0.55 and a minimum of 20 neighboring observations. Trajectories were inferred only when the retained component comprised at least 50% of the selected cells and contained the designated root population.

Slingshot was employed to infer developmental trajectories from the UMAP coordinates and Louvain cluster assignments of the retained cells. Simultaneous principal curves were fitted without curve extension, stretching, reassignment, or reweighting, with curve shrinkage = True and 150 points used to approximate each curve. Pseudotemporal values and lineage-associated weights were extracted for individual cells.

### Protein expression dynamics across pseudotime

To characterize changes in protein abundance along inferred developmental trajectories, generalized additive models (GAMs) were fitted independently for each protein and lineage using mgcv. For analyses of individual lineages, pseudotemporal values were rescaled between 0 and 1, and observations were weighted according to their corresponding Slingshot lineage weights.

Untransformed fluorescence intensities were modeled as a smooth function of pseudotime using Gaussian GAMs with cubic regression splines (basis dimension, *k* = 6), with smoothing parameters estimated by restricted maximum likelihood (REML). Models were fitted to lineages comprising at least 50 observations with sufficient variation in pseudotime and fluorescence intensity. Fitted protein expression profiles were evaluated at 150 or 200 equally spaced positions along the corresponding pseudotemporal axis. The resulting profiles permitted comparisons of the relative timing of changes in protein abundance across individual developmental trajectories.

### Characterization of cellular populations within the developing white matter

To assess alterations in the cellular composition of the developing white matter following the loss of Nf1, cells situated within the dorsal white matter were isolated using manually delineated anatomical ROIs and subjected to additional analyses using Callisto. Phosphorylated proteins (pERK1/2, pACC1, and pS6) were excluded from the dimensionality reduction and clustering analyses and were retained for subsequent assessments of intracellular signaling.

The number of cells belonging to each molecularly defined population was quantified independently for each tissue section. Cellular densities were computed by dividing cell numbers by the cross-sectional area of the corresponding white matter ROI. Areas were converted to mm² using a spatial calibration of 0.9405 µm/pixel.

To assess genotype-associated differences in the distribution of cells in protein expression space, two-dimensional kernel density estimates were computed independently for each genotype over a common grid in UMAP space using the R package MASS. Differences between the resulting probability density estimates were used to define regions of the embedding with genotype enrichment.

### Oligodendrocyte differentiation and intracellular signaling

To assess alterations in the differentiation of oligodendrocytes following the loss of *Nf1*, cells belonging to five molecularly defined oligodendrocyte lineage populations (clusters 1, 2, 4, 8, and 10) were isolated from the dorsal white matter dataset. DBSCAN was performed on their UMAP coordinates (ε = 0.20; minimum number of observations = 15), and cells belonging to the two retained density-based components were subjected to pseudotemporal analyses. Cluster 4, which exhibited molecular properties characteristic of oligodendrocyte progenitor cells, was designated as the origin of the inferred trajectory.

A common developmental trajectory was inferred using cells from both genotypes. Mean pseudotemporal values were computed independently for each tissue section. To assess the abundance of cells at different stages of differentiation, cells were assigned to early (0 ≤ pseudotime < 5), intermediate (5 ≤ pseudotime < 10), or late (pseudotime ≥ 10) pseudotemporal states, and the number of cells associated with each state was quantified.

To explore alterations in intracellular signaling as a function of oligodendrocyte differentiation, GAMs were fitted to fluorescence intensities associated with individual phosphorylated proteins separately for cells from each genotype. Pseudotemporal values were retained from the common developmental trajectory without genotype-specific rescaling, permitting comparisons of phosphorylation profiles along a shared pseudotemporal axis.

### Characterization of retinal cellular composition

Single-cell fluorescence measurements obtained from the ganglion cell layer (GCL) of retinal wholemounts were analyzed using Callisto. Molecularly distinct cellular populations were assigned to one of three major classes: retinal ganglion cells (RGCs), displaced amacrine cells, or vascular-associated cells. RGC populations were further assigned putative molecular family identities on the basis of their protein expression profiles and previously described transcriptomic characterizations of mouse RGCs47.

The relative abundance of individual cellular classes and molecularly defined populations was computed independently for each image by dividing the number of cells belonging to each population by the total number of cells profiled within that image. Genotype-associated differences in the distribution of cells in UMAP space were assessed using two-dimensional kernel density estimates, as described above.

### Quantification of retinal vascular volume

Vascular volume was quantified from z-stacks of retinal wholemounts labeled with fluorophore-conjugated isolectin B4 (IB4). Binary masks of the retinal vasculature were generated by retaining voxels with fluorescence intensities greater than 1,000 arbitrary units. Vascular volume was computed by multiplying the number of voxels contained within each vascular mask by the physical volume of an individual voxel. Images were acquired with lateral pixel dimensions of 0.5669 × 0.5669 µm and axial step sizes of 3 - 4.5 µm, depending on the experimental dataset.

### Quantification of retinal astrocytes and ganglion cells

To independently assess alterations in the abundance of retinal astrocytes and RGCs in OPG mice, retinal wholemounts were immunolabeled for Sox9 and Rbpms, respectively. Analyses of Sox9-expressing cells were restricted to the retinal nerve fiber layer to distinguish astrocytes from Sox9-expressing Müller glia. ROIs corresponding to individual Sox9+ or Rbpms+ cells were imported into R using RImageJROI, and cell numbers were quantified for each image. For whole-retina analyses of RGC abundance and spatial organization, Rbpms-expressing cells were segmented using Cellpose and their centroid coordinates extracted. To identify potential segmentation artifacts situated outside the retina, the Euclidean distance between each cell and its fifth nearest spatial neighbor was computed. Cells with fifth nearest-neighbor distances exceeding the 99.9th percentile of the corresponding distribution for each retinal wholemount were designated as spatial outliers.

### Comparison of RGC family composition following OPG-associated degeneration and optic nerve crush

Single-cell transcriptomic annotations of mouse RGCs profiled at successive time points following optic nerve crush (ONC) were obtained from Tran et al. (2019)57. Transcriptomically defined RGC types and molecularly defined RGC populations resolved using LUMINAS were grouped into corresponding molecular families, comprising intrinsically photosensitive RGCs (ipRGCs), T5-RGCs, T-RGCs, F-RGCs, N- and ON–OFF direction-selective RGCs, ON alpha and M2 RGCs, and OFF alpha RGCs. Remaining classified RGC populations were designated as having unknown family identities, whereas cells lacking transcriptomic type assignments were excluded from the ONC dataset.

For the transcriptomic dataset, the number of cells belonging to each RGC family was expressed as a proportion of the total number of classified RGCs profiled at each time point. For the LUMINAS dataset, the proportion of cells belonging to individual RGC clusters was recalculated relative to the total number of RGCs profiled in each image, and these proportions were averaged by genotype and molecular family. Changes in the relative abundance of RGC families were computed as log₂ ratios relative to the corresponding control populations. Pearson’s correlation coefficients were computed between the resulting profiles of RGC family-associated changes in OPG mice and those obtained at 0.5, 1, 2, 4, 7, and 14 days following ONC.

### Allen Brain Cell Atlas-informed antibody panel design

Single-cell transcriptomic and spatial transcriptomic datasets were accessed through the Allen Brain Cell Atlas (ABCA; https://alleninstitute.github.io/abc_atlas_access/)1,59.

To capture the cellular composition of cortical regions selected for LUMINAS, cellular annotations and spatial coordinates were obtained from a previously published multiplexed error-robust fluorescence in situ hybridization (MERFISH) dataset (C57BL6J-638850). Cells situated within cortical and olfactory subdivisions of the forebrain were isolated on the basis of their anatomical annotations. The relative abundance of individual transcriptomically defined subclasses was computed, and subclasses comprising at least 1% of the cells within the regions under investigation were retained. Single-cell RNA sequencing (scRNA-seq) data corresponding to these subclasses were obtained from the ABCA whole mouse brain 10x Genomics v3 dataset (WMB-10xv3). Transcriptomic data were processed using Seurat, and individual subclasses were downsampled to a maximum of 700 cells. RNA expression measurements were log-normalized using NormalizeData.

To identify molecular markers associated with individual subclasses, genes enriched within each subclass relative to the remaining subclasses were identified using receiver operating characteristic (ROC) analyses implemented in Seurat (FindMarkers; test.use = “roc”, logfc.threshold = 0.25, only.pos = TRUE). Genes exhibiting AUC values greater than 0.85 were considered candidate markers for the derivation of antibody panels. Of the 21 subclasses identified within the cortical regions under investigation, 14 were selected for subsequent analyses, comprising nine glutamatergic subclasses, four GABAergic subclasses, and microglia as a glial outgroup. A panel of 17 molecular markers was derived based on their ability to distinguish these populations and the availability of antibodies suitable for IF in mouse neural tissue.

### Assessment of subclass discriminability

The collective ability of the selected markers to distinguish individual cortical subclasses was assessed using linear discriminant analysis (LDA), implemented in the R package MASS. Transcriptomic measurements corresponding to the selected markers were extracted from the normalized scRNA-seq dataset using Seurat. To account for the detection of related proteins using a common antibody, expression measurements corresponding to Tox and Tox2 were summed.

Cells belonging to each of the 14 selected subclasses were independently partitioned into training and testing datasets by randomly withholding approximately 10% of cells from each subclass (random seed = 123). An LDA model was fitted using expression measurements and subclass annotations from the training dataset, and the resulting model was used to predict the subclass identities of cells in the held-out dataset.

Overall classification accuracy was computed as the proportion of held-out cells correctly assigned to their corresponding subclasses. Subclass-specific classification error rates were computed as the proportion of cells belonging to each subclass that were incorrectly classified. These analyses were employed to assess the putative resolving power of the selected markers using transcriptomic data prior to their implementation in LUMINAS.

### Registration of LUMINAS data to the Allen Common Coordinate Framework

To facilitate comparisons between the spatial organization of cells resolved using LUMINAS and those described in the ABCA, coronal sections of the adult forebrain were registered to the Allen Mouse Brain Common Coordinate Framework version 3^84^ (CCFv3). Registration was performed using STalign85, which employs diffeomorphic metric mapping to align spatially resolved cellular data and anatomical reference datasets. The resulting spatial transformations were employed to assign individual cells in the LUMINAS dataset to their corresponding coordinates and anatomical structures within the CCFv3.

Cellular populations situated within the cortical plate (CTXpl; structure ID 695) were isolated by identifying anatomical structures descended from CTXpl in the Allen anatomical ontology. Comparisons of the spatial and anatomical distributions of cellular populations were restricted to corresponding coronal planes and hemispheres within the LUMINAS and ABCA datasets.

### Molecular correspondence between LUMINAS clusters and Allen subclasses

To assess correspondence between the molecular properties of cellular populations resolved using LUMINAS and those described in the ABCA, fluorescence measurements obtained using LUMINAS were transformed using an inverse hyperbolic sine transformation with a cofactor of 150, as follows:

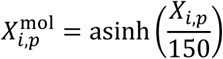

Representative molecular profiles were computed for each LUMINAS cluster by obtaining the median transformed fluorescence intensity associated with individual proteins. For individual Allen subclasses, corresponding molecular profiles were computed from the mean log-normalized RNA expression measurements of genes encoding the proteins assessed using LUMINAS. Expression measurements associated with Tox and Tox2 were combined into a common molecular feature.

To facilitate comparisons between the two modalities, molecular profiles were independently standardized for each marker across cellular populations within each dataset using z-score normalization. Markers exhibiting no variation across cellular populations or containing nonfinite values were excluded. Pearson’s correlation coefficients were computed between the standardized molecular profiles of individual LUMINAS clusters and Allen subclasses across the remaining shared markers. The resulting correlation coefficients were designated measures of molecular correspondence (Mᵣ).

### Spatial correspondence between LUMINAS clusters and Allen subclasses

Spatial correspondence was assessed using the transformed mediolateral and dorsoventral coordinates of cells from the LUMINAS and ABCA MERFISH datasets. Analyses were restricted to the right hemisphere and corresponding cortical regions, with cells from three coronal sections of the LUMINAS dataset included in these comparisons. Two-dimensional Gaussian kernel density estimates (KDEs) were computed independently for each LUMINAS cluster and Allen subclass using a common spatial grid, a kernel bandwidth of 0.15 mm, and a grid spacing of 0.05 mm. Cellular populations comprising fewer than 50 cells were excluded. To restrict comparisons to spatial regions represented in both datasets, KDEs were additionally computed using all cells included in each dataset. Regions in which the overall cellular density exceeded 1% of the maximum density in both datasets were retained as the shared spatial domain. Pearson’s correlation coefficients were computed between the probability density distributions of individual LUMINAS clusters and Allen subclasses within this domain and designated measures of spatial correspondence (Sᵣ).

### Anatomical correspondence between LUMINAS clusters and Allen subclasses

To determine similarities in the representation of cellular populations across anatomically defined subdivisions of the cortex, we identified anatomical regions of the CCFv3 represented in both the LUMINAS and ABCA MERFISH datasets. For each anatomical subdivision, the number of cells belonging to individual LUMINAS clusters or Allen subclasses was quantified and expressed as a proportion of the corresponding cellular population included in the regional analysis. Populations absent from individual anatomical subdivisions were assigned a proportion of zero.

Anatomical composition profiles were generated for individual LUMINAS clusters and Allen subclasses across 47 shared anatomical subdivisions. Spearman’s rank correlation coefficients were computed between the resulting profiles and designated measures of anatomical correspondence (Aᵣ), as follows:

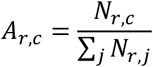

Where *N_r,c_* is the number of cells belonging to population *c* within region *r*, and the denominator comprises all populations included in the corresponding regional comparison.

### Integrated measures of cellular correspondence

To determine cellular correspondence across the three modalities of comparison, we computed a weighted geometric mean of molecular, spatial, and anatomical correlation coefficients for each LUMINAS cluster–Allen subclass pair. Negative correlation coefficients were set to zero prior to integration. Molecular correspondence was assigned a weight of 0.40, whereas spatial and anatomical correspondence were each assigned a weight of 0.30. Correspondence scores were computed only for cellular population pairs for which finite correlation coefficients were available across all three measures, as follows:

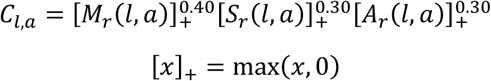

Where *l* and *a* denote individual LUMINAS clusters and Allen subclasses, respectively.

Confidence in the assignment of putative Allen subclass identities to individual LUMINAS clusters was assessed on the basis of the integrated correspondence score, the difference between the highest and second-highest scores, the number of modalities exhibiting positive correlations supported by statistical tests, and the stability of subclass assignments across combinations of modality weights.

To identify populations of scores associated with relatively low and high correspondence, positive correspondence scores were subjected to Gaussian mixture modeling using mclust. Two-component mixture models with equal or unequal component variances were considered. The resulting distributions informed the selection of a correspondence score threshold of 0.45. For each of the 14 Allen subclasses under investigation, the LUMINAS cluster exhibiting the highest correspondence score was identified as its putative counterpart.

These assignments were considered putative cellular correspondences rather than definitive assignments of cellular identity, and individual LUMINAS clusters were not constrained to correspond uniquely to individual Allen subclasses.

## QUANTIFICATION AND STATISTICAL ANALYSIS

Quantitative and statistical analyses were performed in R using rstatix, lme4, emmeans, mgcv, and SpatialPack. Given the scale of the spatial proteomic analyses performed in this study, quantitative measurements were generally obtained at the level of individual tissue sections or imaged regions. For comparisons of cellular composition, measurements obtained from individual cells were aggregated by tissue section or image prior to statistical analyses. Where multiple measurements were obtained from individual sections or images, linear mixed-effects models incorporating image identity as a random intercept were employed, as indicated below. The number of animals, tissue sections, images, and cells included in individual experiments is indicated in the corresponding figure legends.

### Assessment of antibody elution and fluorescence fidelity

To assess changes in fluorescence intensity across successive rounds of immunolabeling and elution, normalized fluorescence intensities were compared to those obtained during the initial round of immunolabeling using two-sided paired t-tests, performed independently for each protein and elution buffer (Figure 1G–H). P values were adjusted for multiple comparisons using the Benjamini–Hochberg procedure. These analyses comprised three images each for the Kramer and Hsu elution buffers and six images for the LUMINAS elution buffer.

To assess differences in the spatial fidelity of successive rounds of immunolabeling, elution efficiency, and signal-to-background ratios, measurements obtained across staining and elution cycles were pooled for individual proteins and compared between the LUMINAS elution buffer and each of the previously described 4i elution buffers using two-sided Wilcoxon rank-sum tests (Figure S1C and S1G–I). P values were adjusted across comparisons using the Holm procedure.

### Assessment of image registration and tyramide-associated fluorescence retention

Normalized cross-correlation (NCC) values obtained prior to and following image registration were compared using paired Wilcoxon signed-rank tests (Figures S1B and S2A–B). Comparisons of NCC values obtained using successive implementations of the image registration workflow were performed using paired Wilcoxon signed-rank tests with correction for multiple comparisons (Figure S2E–F).

To assess the retention of fluorescence associated with tyramide-mediated Ascl1 immunolabeling, fluorescence intensities obtained following successive rounds of elution were compared to those obtained prior to elution using paired t-tests (Figure S2H). *P* values were adjusted for multiple comparisons.

### White matter cellular composition and oligodendrocyte differentiation

Genotype-associated differences in the density and abundance of molecularly defined cellular populations within the dorsal white matter were assessed using linear mixed-effects models (Figures 3G and S3F). Models incorporated genotype, cluster identity, and their interaction as fixed effects, with image identity included as a random intercept to account for repeated measurements of cellular populations within individual tissue sections. Similarly, genotype-associated differences in the abundance of oligodendrocyte lineage cells occupying distinct pseudotemporal states were assessed using a linear mixed-effects model incorporating genotype, pseudotemporal category (early, intermediate, and late), and their interaction as fixed effects, with image identity included as a random intercept (Figure 3I).

For each model, estimated marginal means were obtained using emmeans, and pairwise comparisons between genotypes were performed independently for individual cellular populations or pseudotemporal categories. P values were adjusted across comparisons using the Benjamini–Hochberg procedure. Mean pseudotemporal values of oligodendrocyte lineage cells were computed independently for each tissue section and compared between genotypes using a two-sided Welch’s t-test (Figure S3H; n = 3 sections per genotype). Differentiation state-dependent changes in protein abundance and phosphorylation were modeled using generalized additive models, as described above.

### Retinal cellular composition and vascular volume

Genotype-associated differences in the relative abundance of major retinal cellular classes and molecularly defined cellular populations were assessed using linear mixed-effects models (Figure 4F and 4I). Models incorporated genotype, cellular class or cluster identity, and their interaction as fixed effects, with image identity included as a random intercept. Pairwise comparisons between genotypes were performed using estimated marginal means, and *P* values were adjusted across comparisons using the Benjamini–Hochberg procedure.

Retinal vascular volumes were compared between genotypes using a two-sided Wilcoxon rank-sum test (Figure 4H; n = 18 imaged regions per genotype from 4 animals). Similarly, the numbers of Sox9- and Rbpms-expressing cells were compared between genotypes using two-sided Wilcoxon rank-sum tests (Figure S4D–E). These analyses comprised eight images per genotype for Sox9 and 14 control and 16 OPG images for Rbpms (*n* = 3 animals per genotype). Correspondence between changes in the relative abundance of molecularly defined RGC families in OPG mice and those observed following optic nerve crush was assessed using Pearson’s correlation coefficients and their associated *P* values (Figure 4J).

### Cross-modal cellular correspondence

The significance of molecular correlations between LUMINAS clusters and Allen subclasses was assessed using Pearson’s correlation tests. Positive molecular correlations with unadjusted P values less than 0.01 were considered to provide evidence of molecular correspondence (Figure 5H).

Given the spatial autocorrelation inherent to kernel density estimates, the significance of spatial correlations was assessed using a modified t-test implemented in SpatialPack (modified.ttest). Analyses employed 13 distance classes, with spatial grids subsampled at intervals of two grid positions to reduce computational requirements. P values were adjusted across cellular population pairs using the Bonferroni procedure (Figure 5L).

The significance of anatomical correlations was assessed using Spearman’s rank correlation tests, with P values adjusted across cellular population pairs using the Bonferroni procedure (Figure S6D). Integrated correspondence scores and Gaussian mixture modeling were employed to determine relative correspondence between cellular populations and were not interpreted as formal statistical tests of cellular identity.

Unless otherwise indicated, data are presented as mean ± standard deviation (SD) or mean ± standard error of the mean (SEM), as indicated in the corresponding figure legends. Statistical significance was designated as follows: ns, not significant; *P* < 0.05 (*)*; P <* 0.01 (**)*; P* < 0.001 (***); and *P* < 0.0001 (****). Where corrections for multiple comparisons were employed, significance was determined using adjusted *P* values.

## ACKNOWLEDGEMENTS

The authors would like to thank Dr. Matthew Kofron, PhD at the Bioimaging & Analysis Facility (BAF) for his input on confocal imaging. We thank Justin Amend and Jesse Hickman for their early input in the project. This work was supported by NIH R01-NS126108, a Basic and Translational Laboratory Scholar award from Neurofibromatosis Therapeutic Acceleration Program, and CCHMC RIP Award to JER; the Knights Templar Eye Foundation Early Career Award and NIH K99-EY036954 to BKY; NIH P30-EY026877, a Gilbert Family Foundation Vision Restoration Initiative Award, and an unrestricted grant from Research to Prevent Blindness, Inc. to JLG; R01-NS088529 and R01-NS150643 to RRW.

## AUTHOR CONTRIBUTIONS

SPD and JER conceived and designed the study. SPD, MH, BY, JDFS, DN, AF, and RMS performed experiments, and SPD analyzed the data. BY, JG, RRW, and JER provided experimental tissue and reagents for LUMINAS experiments. SPD, RRW, and JER wrote the manuscript. RRW and JER secured funding. SPD, RRW, and JER supervised the project.

## DECLARATION OF AI AND AI-ASSISTED TECHNOLOGIES

During the preparation of this work, the authors used OpenAI ChatGPT 6.2 to support certain coding tasks, assist with refining the main text to improve conciseness and readability, and identify potentially relevant citations. After using this tool, the authors reviewed and edited the content as needed and take full responsibility for the final content of the publication.

## SUPPLEMENTAL FIGURES

**Figure S1.**
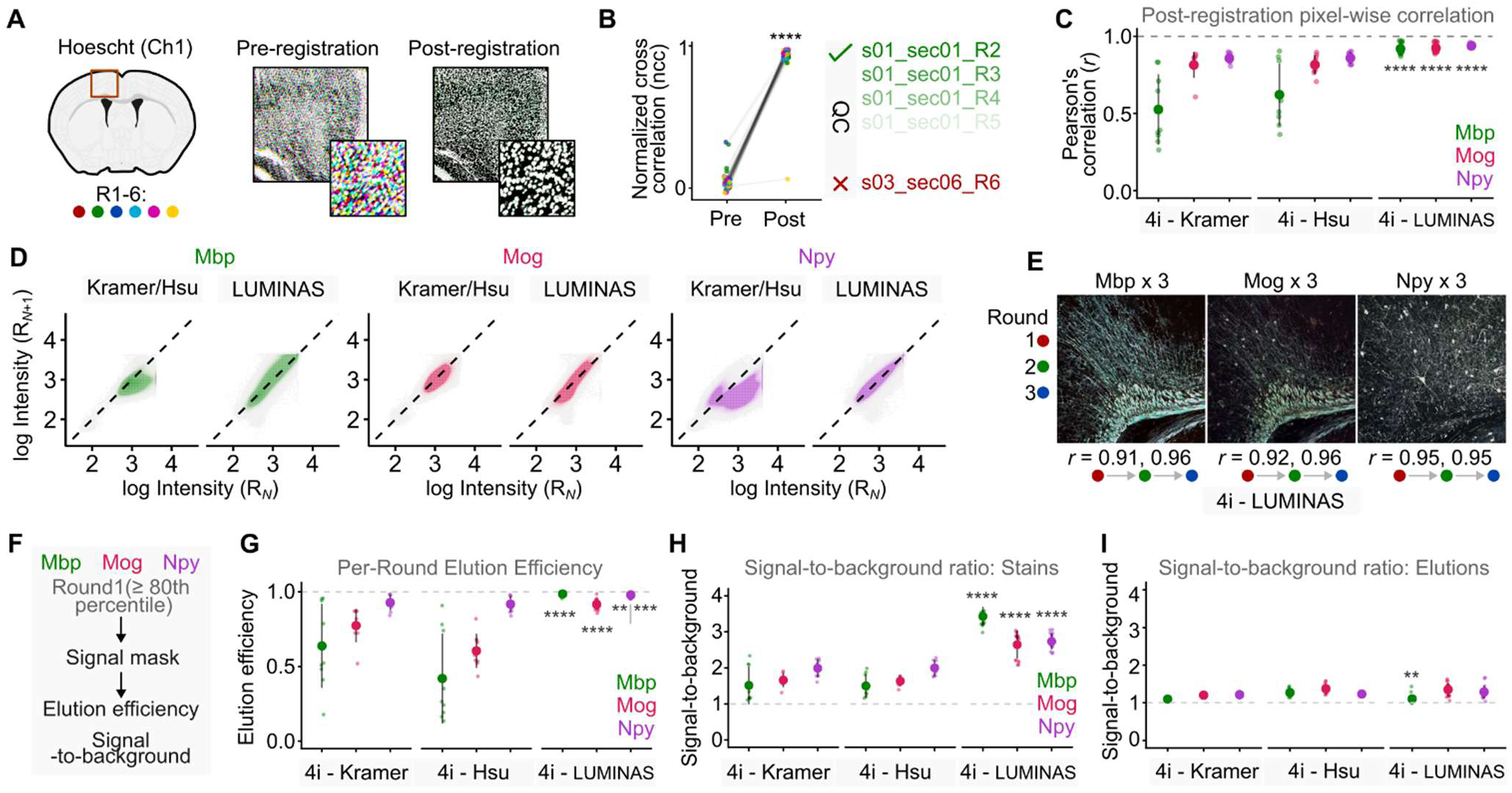
Characterization of image registration, fluorescence fidelity, and antibody elution across successive rounds of immunolabeling. Related to Figure 1. (A) Representative superimpositions of nuclear fluorescence images acquired across six rounds of imaging, prior to and following image registration. (B) Normalized cross-correlation (NCC) values between nuclear fluorescence images prior to and following image registration. Individual paired measurements are connected by lines, and green and red regions indicate acceptable and unacceptable registration outcomes, respectively. Statistical significance was determined using a two-sided paired Wilcoxon signed-rank test (n = 60 paired registration measurements; *P* = 1.67 × 10⁻¹¹). (C) Spatial fidelity of successive rounds of immunolabeling for Mbp, Mog, and Npy, assessed using Pearson’s correlation coefficients (r) computed between pixel fluorescence intensities across pairwise combinations of the three staining rounds. (D) Bivariate distributions of pixel fluorescence intensities associated with successive rounds of immunolabeling for Mbp, Mog, and Npy using the indicated elution buffers. The dashed diagonal indicates unity. (E) Representative superimpositions of fluorescence images associated with three successive rounds of immunolabeling for the indicated proteins, illustrating the spatial fidelity of repeated immunolabeling. (F) Schematic representation of the approach employed to quantify signal- and background-associated fluorescence across successive rounds of immunolabeling and elution. Pixels with fluorescence intensities at or above the 80th percentile during the initial round of immunolabeling were designated as signal pixels, and the remaining pixels were designated as background pixels. (G) Elution efficiencies for Mbp, Mog, and Npy across three successive staining–elution cycles, computed from background-corrected fluorescence intensities obtained prior to and following elution. The dashed line indicates complete removal of background-corrected fluorescence. (H and I) Signal-to-background ratios (SBRs) associated with Mbp, Mog, and Npy following successive rounds of immunolabeling (H) and antibody elution (I). The dashed line indicates an SBR of 1. For (C) and (G–I), data are presented as mean ± SD. Measurements obtained across staining-round pairs (C) or staining–elution cycles (G–I) were pooled for individual images, yielding n = 9 observations each for the Kramer and Hsu elution buffers and n = 18 observations for the LUMINAS elution buffer, derived from three, three, and six images, respectively. Comparisons between LUMINAS and each of the previously described elution buffers were performed using two-sided Wilcoxon rank-sum tests with Holm correction for multiple comparisons. NCC, normalized cross-correlation; SBR, signal-to-background ratio. ns, not significant; *P* < 0.05 (*), *P* < 0.01 (**), *P* < 0.001 (***), and *P* < 0.0001 (****). Adjusted *P* values are reported where correction for multiple comparisons was performed.

**Figure S2.**
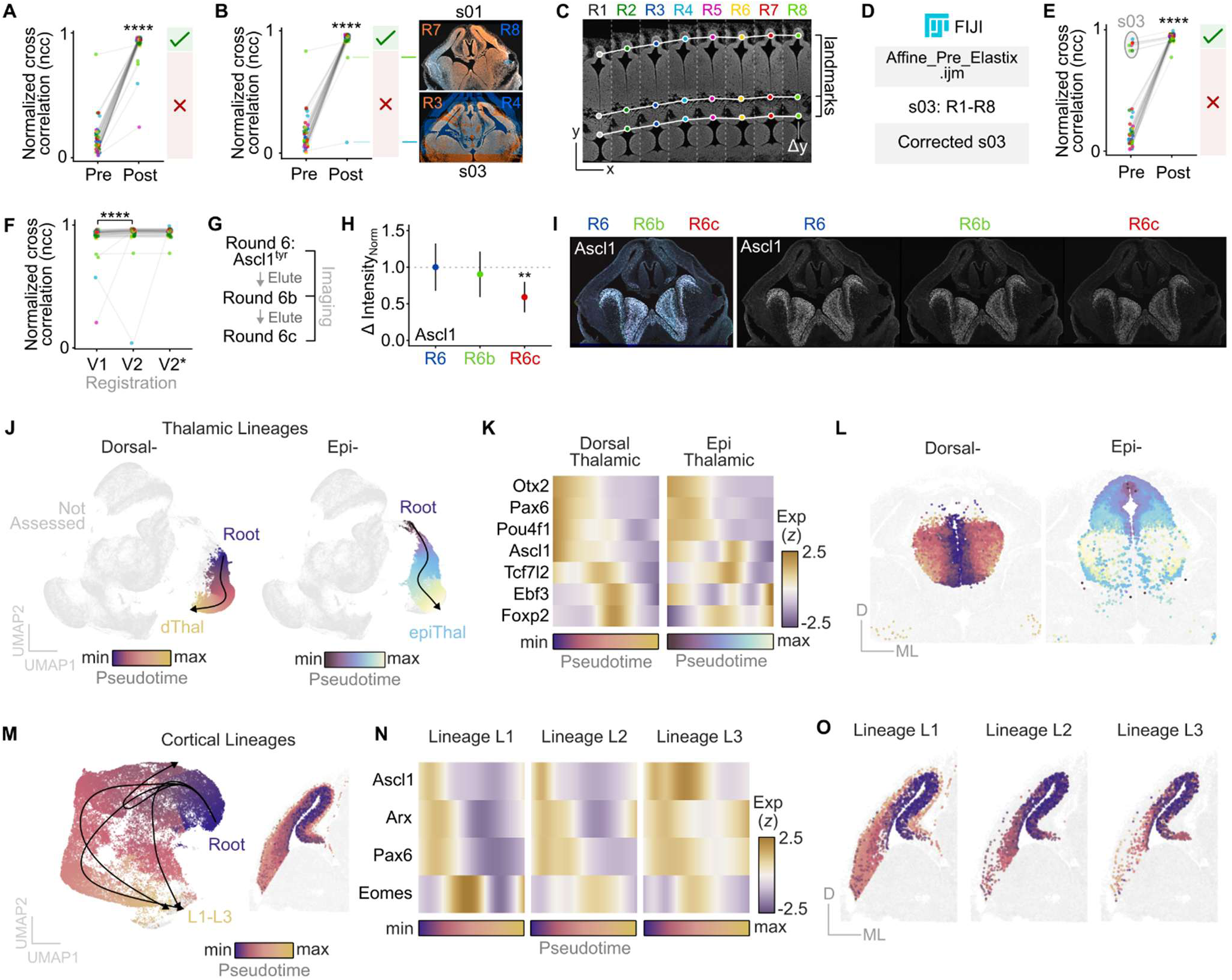
Optimization of image registration and characterization of developmental trajectories in the embryonic forebrain. Related to Figure 2. (A and B) Normalized cross-correlation (NCC) values between nuclear fluorescence images prior to and following image registration using successive implementations of the LUMINAS registration workflow. Representative superimpositions of nuclear fluorescence images illustrating successful (S01, R7–R8) and unsuccessful (S03, R3–R4) registration are depicted in (B). Statistical comparisons were performed using two-sided paired Wilcoxon signed-rank tests (n = 42 paired registration measurements for each implementation; *P* = 4.55 × 10⁻¹³ for each comparison). (C) Representative nuclear fluorescence images of section S03 acquired across successive rounds of immunolabeling (R1–R8). Corresponding anatomical landmarks illustrate progressive displacements of the tissue across imaging rounds. (D) Schematic representation of the preliminary affine transformation implemented in FIJI (Affine_Pre_Elastix.ijm) to correct tissue distortions prior to registration using elastix. (E) NCC values between nuclear fluorescence images prior to and following registration after incorporation of preliminary affine transformations for section S03. (F) Comparison of post-registration NCC values obtained using three successive implementations of the LUMINAS registration workflow (V1, V2, and V2*). Statistical comparisons were performed using two-sided paired Wilcoxon signed-rank tests with correction for multiple comparisons (n = 42 paired measurements per comparison; adjusted *P* = 9.06 × 10⁻⁹ for V1 versus V2 and adjusted *P* = 0.272 for V2 versus V2*). (G) Schematic representation of the experimental approach employed to assess the retention of fluorescence associated with tyramide-mediated Ascl1 immunolabeling (R6) following two successive rounds of antibody elution (R6b and R6c). (H) Relative fluorescence intensities associated with tyramide-mediated Ascl1 immunolabeling following successive rounds of antibody elution, normalized to fluorescence intensities obtained prior to elution. Comparisons with R6 were performed using two-sided paired t-tests with correction for multiple comparisons (n = 3 paired measurements; adjusted *P* = 0.092 for R6b and adjusted *P* = 0.005 for R6c). (I) Representative superimposition and individual fluorescence images associated with Ascl1 immunolabeling prior to elution (R6) and following two successive rounds of elution (R6b and R6c). (J) Pseudotemporal analyses of cells associated with the developing dorsal thalamus and epithalamus. (K) Dynamics of transcription factor expression along the dorsal thalamic and epithalamic developmental trajectories. (L) Spatial distribution of cells associated with the dorsal thalamic and epithalamic developmental trajectories, colored according to their pseudotemporal states. (M) Pseudotemporal analysis of cells situated within the developing cerebral cortex, revealing three putative developmental trajectories (L1–L3). (N) Dynamics of transcription factor expression along individual cortical developmental trajectories. (O) Spatial distribution of cells associated with the three cortical developmental trajectories, colored according to their pseudotemporal states. Pseudotemporal trajectories were inferred using Slingshot, and transcription factor expression dynamics were estimated using generalized additive models, as described in STAR Methods. NCC, normalized cross-correlation; dThal, dorsal thalamus; epiThal, epithalamus; D, dorsal; ML, mediolateral; L, lineage. ns, not significant; *P* < 0.05 (*), *P* < 0.01 (**), *P* < 0.001 (***), and *P* < 0.0001 (****). Adjusted *P* values are reported where correction for multiple comparisons was performed.

**Figure S3.**
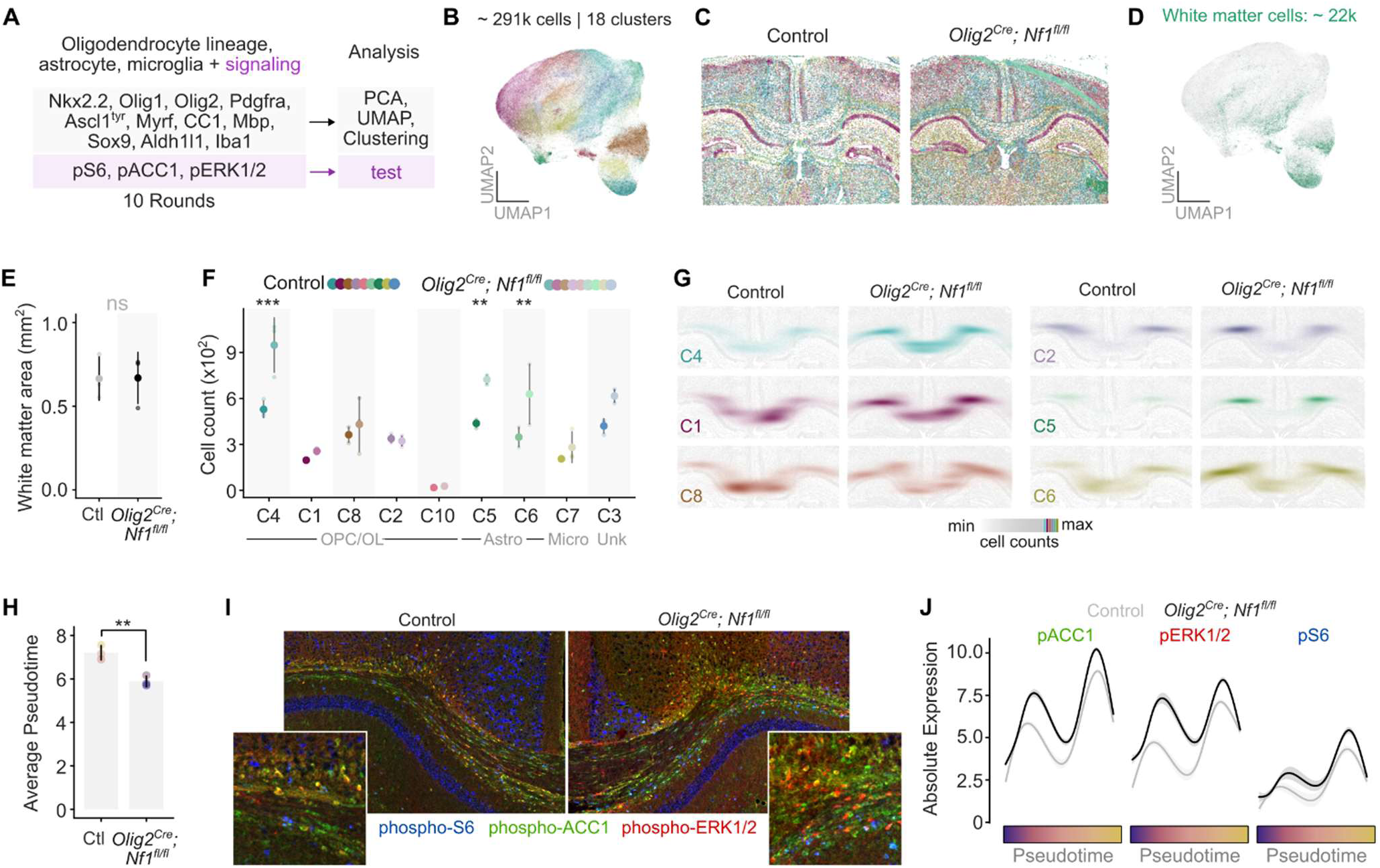
Alterations in the abundance, spatial distribution, and signaling properties of glial populations following the loss of Nf1. Related to Figure 3. (A) Schematic representation of the analytical approach employed to characterize glial populations and their intracellular signaling properties. Proteins associated with cellular identity and differentiation were used for dimensionality reduction and clustering, whereas phosphorylated proteins were retained for subsequent analyses. (B) UMAP of single-cell protein expression data obtained from six coronal sections of the P14 mouse forebrain (∼291,000 cells). Cells are colored according to their assigned clusters (18 clusters). (C) Spatial distribution of molecularly distinct cellular populations identified in (B) in representative coronal sections from control and *Olig2^Cre^; Nf1^fl/fl^* mice. (D) Distribution of cells situated within the dorsal white matter (green) in UMAP space (∼22,000 cells). (E) Cross-sectional area of the dorsal white matter in coronal sections from control and *Olig2^Cre^; Nf1^fl/fl^* mice. Data are presented as mean ± SD; n = 3 sections per genotype. (F) Number of cells belonging to the indicated molecularly defined populations within the dorsal white matter of control and *Olig2^Cre^; Nf1^fl/fl^* mice. Data are presented as mean ± SD; n = 3 sections per genotype. Genotype-associated differences were assessed using a linear mixed-effects model incorporating genotype, cluster identity, and their interaction as fixed effects and image identity as a random intercept, followed by pairwise comparisons of estimated marginal means with Benjamini–Hochberg correction. (G) Spatial density distributions of selected oligodendrocyte lineage (C4, C1, C8, and C2) and astrocytic (C5 and C6) populations within the dorsal white matter of representative control and *Olig2^Cre^; Nf1^fl/fl^* mice. (H) Mean pseudotemporal values of oligodendrocyte lineage cells from control and *Olig2^Cre^; Nf1^fl/fl^* mice, computed independently for each tissue section. Data are presented as mean ± SD; n = 3 sections per genotype. Statistical significance was determined using a two-sided Welch’s t-test (*P* = 0.00659). (I) Representative multiplex fluorescence images depicting phosphorylated S6 (blue), ACC1 (green), and ERK1/2 (red) within the developing white matter of control and *Olig2^Cre^; Nf1^fl/fl^* mice. Insets depict regions at higher magnification. (J) Fluorescence intensities associated with pACC1, pERK1/2, and pS6 as a function of pseudotime in oligodendrocyte lineage cells from control (gray) and *Olig2^Cre^; Nf1^fl/fl^* (black) mice. Protein phosphorylation profiles were estimated using genotype-specific generalized additive models fitted along a common pseudotemporal axis. OPC, oligodendrocyte progenitor cell; OL, oligodendrocyte; Astro, astrocyte; Micro, microglia; Unk, unknown cellular identity. ns, not significant; *P* < 0.05 (*), *P* < 0.01 (**), *P* < 0.001 (***), and *P* < 0.0001 (****). Adjusted *P* values are reported where correction for multiple comparisons was performed.

**Figure S4.**
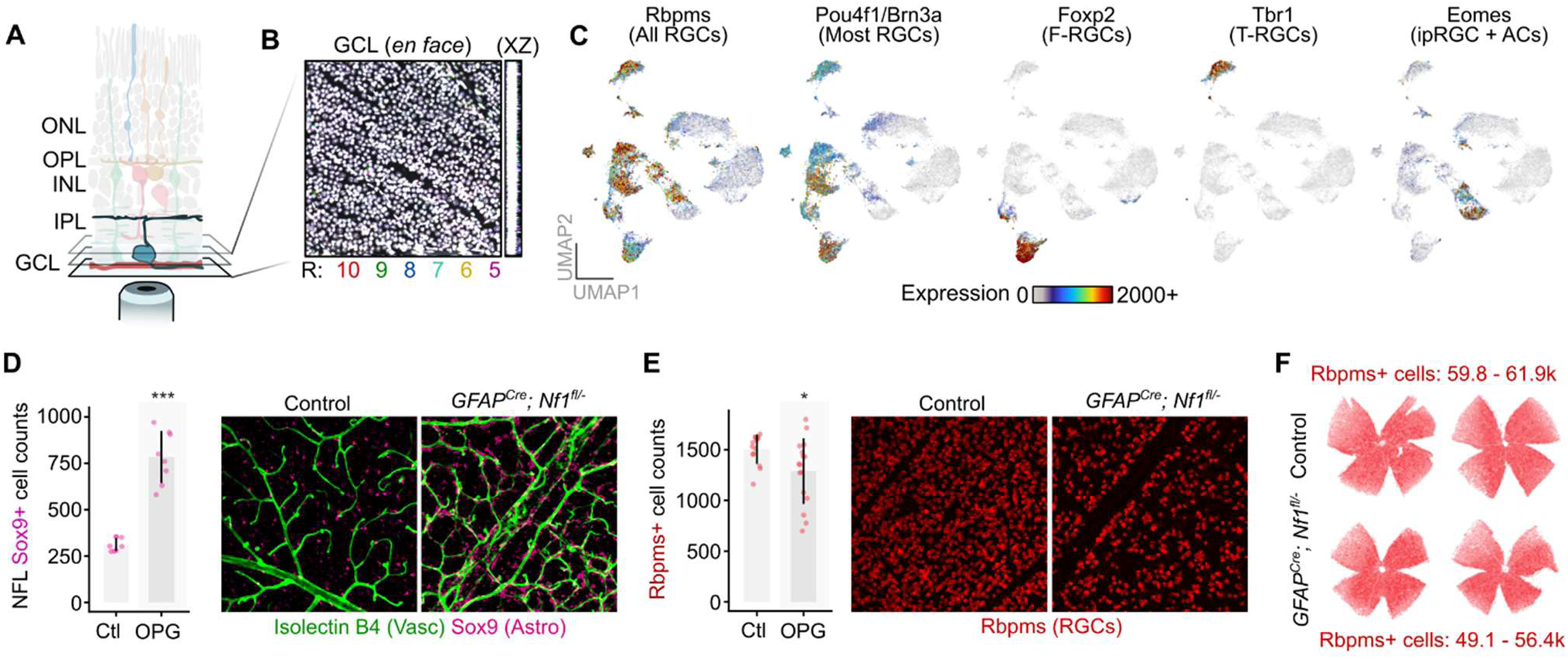
Application of LUMINAS to retinal wholemounts and characterization of alterations in retinal cellular composition in OPG mice. Related to Figure 4. (A) Schematic representation of the imaging approach employed to characterize the cellular composition of the ganglion cell layer (GCL) of retinal wholemounts using LUMINAS. (B) Representative superimposition of nuclear fluorescence images acquired across six successive rounds of labeling (R5–R10) following image registration. En face and orthogonal (XZ) projections of the registered fluorescence volumes are depicted. (C) Distribution of fluorescence intensities associated with selected molecular markers of retinal ganglion cells (RGCs) in UMAP space, illustrating the molecular properties of individual RGC populations resolved using LUMINAS. (D) Number of Sox9-expressing cells within the retinal nerve fiber layer (NFL) of control and optic pathway glioma (OPG) mice, together with representative fluorescence images depicting the retinal vasculature (IB4; green) and astrocytes (Sox9; magenta). Data are presented as mean ± SD; n = 8 imaged retinal regions per genotype. Statistical significance was determined using a two-sided Wilcoxon rank-sum test (*P* = 0.000155). (E) Number of Rbpms-expressing RGCs within imaged regions of control and OPG retinas, together with representative fluorescence images of Rbpms immunolabeling in the GCL. Data are presented as mean ± SD; n = 14 control and 16 OPG imaged retinal regions. Statistical significance was determined using a two-sided Wilcoxon rank-sum test (*P* = 0.0344). (F) Spatial distribution of Rbpms-expressing RGCs across representative retinal wholemounts from control and OPG mice. The range of total Rbpms-expressing cell counts across the depicted retinas is indicated for each genotype. LUMINAS analyses were performed using n = 2 mice per genotype. Confirmatory analyses of Sox9- and Rbpms-expressing cells were performed in a larger cohort (n = 4 mice [confirm per genotype or total]). ONL, outer nuclear layer; OPL, outer plexiform layer; INL, inner nuclear layer; IPL, inner plexiform layer; GCL, ganglion cell layer; NFL, nerve fiber layer; Ctl, control; OPG, optic pathway glioma. *P* < 0.05 (*)*; P <* 0.001 (***).

**Figure S5.**
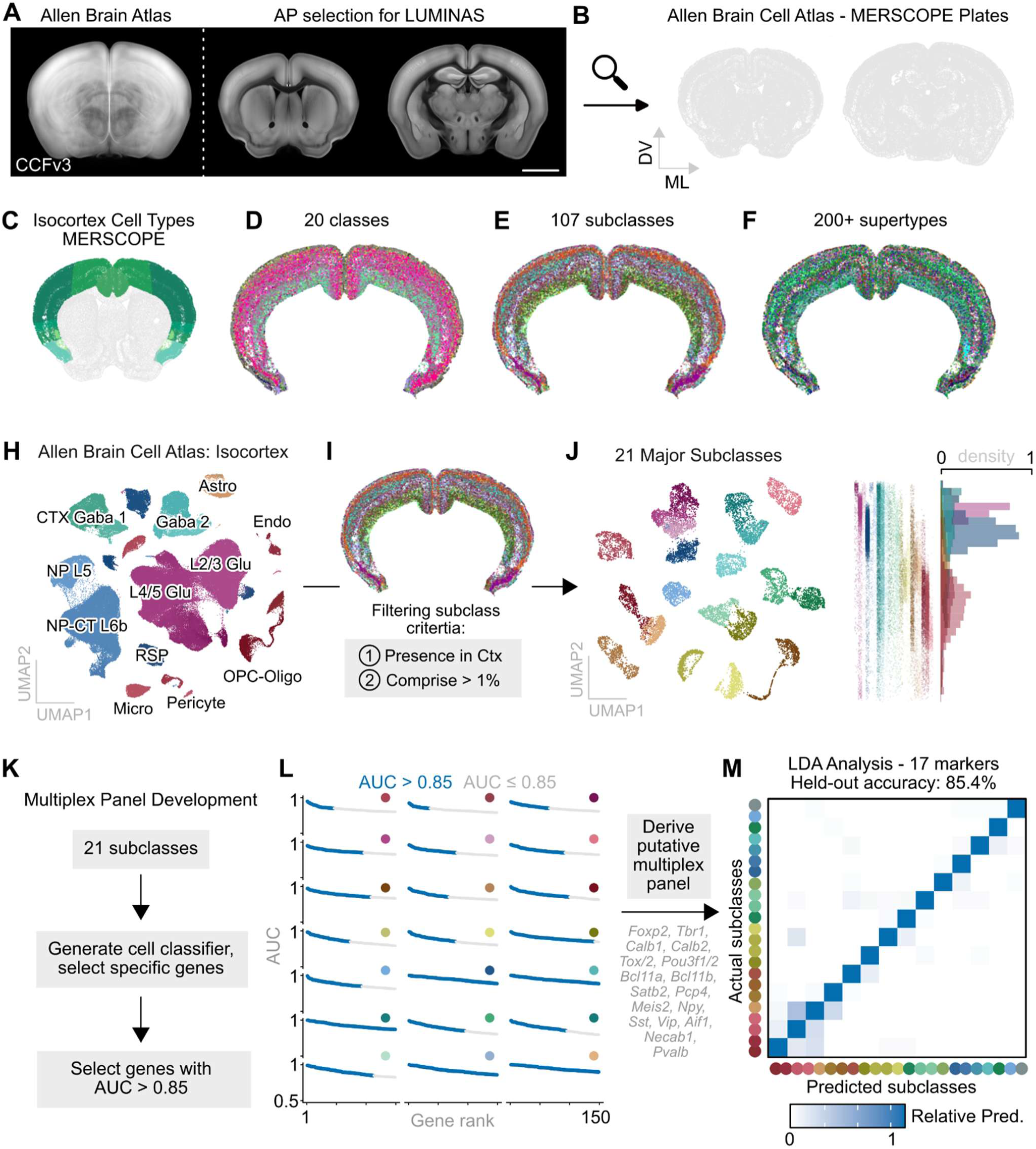
Derivation of a multiplex immunofluorescence panel for the characterization of cortical cellular populations using the Allen Brain Cell Atlas. Related to Figure 5. (A) Representative coronal planes of the Allen Mouse Brain Common Coordinate Framework version 3 (CCFv3), depicting anteroposterior positions selected for analyses using LUMINAS. (B) Spatial distribution of cells profiled using multiplexed error-robust fluorescence in situ hybridization (MERFISH) at corresponding anteroposterior positions. (C–F) Spatial distribution of cells situated within the cortical regions under investigation (C), colored according to their assigned transcriptomic classes (D), subclasses (E), and supertypes (F). (H) UMAP of single-cell transcriptomic data corresponding to cellular populations of the mouse cortex, obtained from the Allen Brain Cell Atlas (ABCA). Major neuronal and non-neuronal populations are indicated. (I) Schematic representation of the approach employed to identify major cellular subclasses within the cortical regions under investigation. Subclasses were retained if they individually comprised at least 1% of the cells within the regions assessed. (J) UMAP of cells belonging to the 21 major cellular subclasses identified in (I), together with their spatial and laminar distributions. Laminar positions were estimated by computing the signed perpendicular displacement of individual cells from a principal curve fitted to their spatial coordinates. (K) Schematic representation of the approach employed to identify molecular markers capable of discriminating individual cellular subclasses using receiver operating characteristic (ROC) analyses of single-cell transcriptomic data. (L) Ranked area under the ROC curve (AUC) values for genes associated with individual cellular subclasses. Genes exhibiting AUC values greater than 0.85 are indicated in blue. A panel of 17 molecular markers was derived to distinguish 14 of the 21 major subclasses, comprising 13 neuronal subclasses and microglia as a glial outgroup. (M) Confusion matrix depicting the performance of linear discriminant analysis (LDA) in assigning individual cells to their corresponding transcriptomically defined subclasses using the 17 selected molecular markers. Approximately 90% of cells within each subclass were used to train the classifier, and the remaining 10% were used to assess classification performance. Overall classification accuracy in the held-out dataset was 85.4%. Glu, glutamatergic neurons; Gaba, GABAergic neurons; Astro, astrocytes; Micro, microglia; OPC, oligodendrocyte progenitor cells; Oligo, oligodendrocytes; Endo, endothelial cells; RSP, retrosplenial cortex; AP, anteroposterior; DV, dorsoventral; ML, mediolateral.

**Figure S6.**
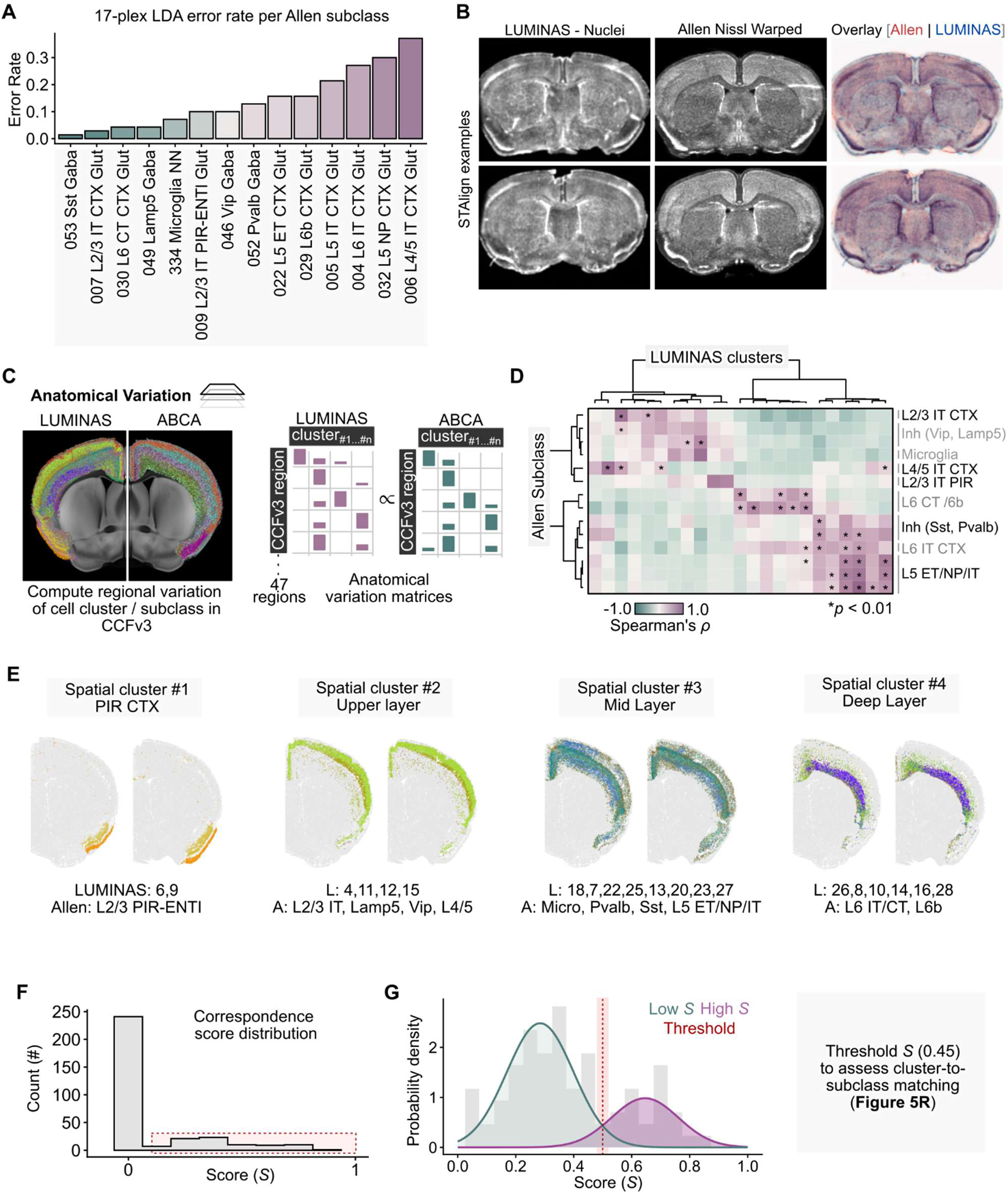
Assessment of subclass discriminability and integration of spatial and anatomical information to ascertain correspondence between LUMINAS clusters and Allen subclasses. Related to Figure 5. (A) Subclass-specific classification error rates obtained following linear discriminant analysis (LDA) of transcriptomic measurements of the 17 molecular markers selected for LUMINAS. Classification error was computed as the proportion of cells belonging to each subclass in the held-out dataset that were incorrectly classified. (B) Representative examples of the registration of coronal sections of the mouse forebrain to the Allen Mouse Brain Common Coordinate Framework version 3 (CCFv3) using STalign. Nuclear fluorescence images obtained using LUMINAS, corresponding transformed reference atlas images, and superimpositions of the two images are depicted. (C) Schematic representation of the approach employed to ascertain similarities in the anatomical distributions of cellular populations resolved using LUMINAS and those described in the Allen Brain Cell Atlas (ABCA). The relative representation of individual LUMINAS clusters and Allen subclasses across 47 shared anatomical subdivisions of the CCFv3 was used to generate anatomical composition profiles. (D) Anatomical correspondence between LUMINAS clusters and Allen subclasses, assessed using Spearman’s rank correlation coefficients (ρ) computed between their anatomical composition profiles. Statistical significance was assessed using two-sided Spearman correlation tests, with Bonferroni correction across cellular population pairs. (E) Spatial distributions of LUMINAS clusters and Allen subclasses belonging to four groups identified through hierarchical clustering of their spatial correlations. These groups correspond broadly to cellular populations situated within the piriform cortex and the superficial, intermediate, and deep layers of the isocortex. (F) Distribution of integrated correspondence scores (S) for LUMINAS cluster–Allen subclass pairs. The distribution of positive correspondence scores is delineated by the dashed box. (G) Probability density distributions obtained following fitting of a two-component Gaussian mixture model to positive correspondence scores. The resulting distributions of relatively low (green) and high (magenta) correspondence scores were used to inform the selection of a correspondence threshold of 0.45 (dashed line) for prioritizing putative matches between LUMINAS clusters and Allen subclasses. The correspondence threshold represents an empirically informed criterion for identifying relatively high cellular correspondence and does not constitute a statistical significance threshold. L, LUMINAS clusters; A, Allen subclasses; PIR, piriform cortex; CTX, cortex; IT, intratelencephalic; ET, extratelencephalic; NP, near-projecting; CT, corticothalamic; Micro, microglia.

## REFERENCES

1. Yao, Z., van Velthoven, C.T.J., Kunst, M., Zhang, M., McMillen, D., Lee, C., Jung, W., Goldy, J., Abdelhak, A., Aitken, M., et al. (2023). A high-resolution transcriptomic and spatial atlas of cell types in the whole mouse brain. Nature 624, 317–332. 10.1038/s41586-023-06812-z.

2. Holt, C.E., Martin, K.C., and Schuman, E.M. (2019). Local translation in neurons: visualization and function. Nat Struct Mol Biol 26, 557–566. 10.1038/s41594-019-0263-5.

3. Zhu, F., Cizeron, M., Qiu, Z., Benavides-Piccione, R., Kopanitsa, M.V., Skene, N.G., Koniaris, B., DeFelipe, J., Fransén, E., Komiyama, N.H., et al. (2018). Architecture of the Mouse Brain Synaptome. Neuron 99, 781–799.e10. 10.1016/j.neuron.2018.07.007.

4. Wu, T., Jiang, L., Mukhtar, T., Wang, L., Jian, R., Wang, C., Trinh, T., Kriegstein, A.R., Snyder, M., and Li, J. (2026). Single-cell proteomic landscape of the developing human brain. Nat Biotechnol 44, 1391–1404. 10.1038/s41587-025-02980-7.

5. Bressan, D., Battistoni, G., and Hannon, G.J. (2023). The dawn of spatial omics. Science 381, eabq4964. 10.1126/science.abq4964.

6. Lin, J.-R., Izar, B., Wang, S., Yapp, C., Mei, S., Shah, P.M., Santagata, S., and Sorger, P.K. (2018). Highly multiplexed immunofluorescence imaging of human tissues and tumors using t-CyCIF and conventional optical microscopes. eLife 7, e31657. 10.7554/eLife.31657.

7. Gut, G., Herrmann, M.D., and Pelkmans, L. (2018). Multiplexed protein maps link subcellular organization to cellular states. Science 361, eaar7042. 10.1126/science.aar7042.

8. Watson, S.S., Duc, B., Kang, Z., de Tonnac, A., Eling, N., Font, L., Whitmarsh, T., Massara, M., Bodenmiller, B., Hausser, J., et al. (2024). Microenvironmental reorganization in brain tumors following radiotherapy and recurrence revealed by hyperplexed immunofluorescence imaging. Nat Commun 15, 3226. 10.1038/s41467-024-47185-9.

9. Hsu, J., Nguyen, K.T., Bujnowska, M., Janes, K.A., and Fallahi-Sichani, M. (2024). Protocol for iterative indirect immunofluorescence imaging in cultured cells, tissue sections, and metaphase chromosome spreads. STAR Protocols 5. 10.1016/j.xpro.2024.103190.

10. D’Souza, S.P. (2026). LUMINAS/LUMIAS_DSouza_2026 V.1. 10.17504/protocols.io.36wgq29z3gk5/v1.

11. Kramer, B.A., Castillo, J.S. del, Pelkmans, L., and Gut, G. (2023). Iterative Indirect Immunofluorescence Imaging (4i) on Adherent Cells and Tissue Sections. Bio-protocol 13. 10.21769/BioProtoc.4712.

12. Kiecker, C., and Lumsden, A. (2004). Hedgehog signaling from the ZLI regulates diencephalic regional identity. Nat Neurosci 7, 1242–1249. 10.1038/nn1338.

13. Guo, Q., and Li, J.Y.H. (2019). Defining developmental diversification of diencephalon neurons through single cell gene expression profiling. Development 146, dev174284. 10.1242/dev.174284.

14. Fjodorova, M., Noakes, Z., and Li, M. (2015). How to make striatal projection neurons. Neurogenesis 2, e1100227. 10.1080/23262133.2015.1100227.

15. Ruiz-Reig, N., and Studer, M. (2017). Rostro-Caudal and Caudo-Rostral Migrations in the Telencephalon: Going Forward or Backward? Front Neurosci 11, 692. 10.3389/fnins.2017.00692.

16. Roychoudhury, K., Salomone, J., Qin, S., Cain, B., Adam, M., Potter, S.S., Nakafuku, M., Gebelein, B., and Campbell, K. (2020). Physical interactions between Gsx2 and Ascl1 balance progenitor expansion versus neurogenesis in the mouse lateral ganglionic eminence. Development 147, dev185348. 10.1242/dev.185348.

17. Colasante, G., Collombat, P., Raimondi, V., Bonanomi, D., Ferrai, C., Maira, M., Yoshikawa, K., Mansouri, A., Valtorta, F., Rubenstein, J.L.R., et al. (2008). Arx Is a Direct Target of Dlx2 and Thereby Contributes to the Tangential Migration of GABAergic Interneurons. J Neurosci 28, 10674–10686. 10.1523/JNEUROSCI.1283-08.2008.

18. Fulp, C.T., Cho, G., Marsh, E.D., Nasrallah, I.M., Labosky, P.A., and Golden, J.A. (2008). Identification of Arx transcriptional targets in the developing basal forebrain. Hum Mol Genet 17, 3740–3760. 10.1093/hmg/ddn271.

19. Ehrman, L.A., Mu, X., Waclaw, R.R., Yoshida, Y., Vorhees, C.V., Klein, W.H., and Campbell, K. (2013). The LIM homeobox gene Isl1 is required for the correct development of the striatonigral pathway in the mouse. Proc Natl Acad Sci U S A 110, E4026–4035. 10.1073/pnas.1308275110.

20. Lu, K.-M., Evans, S.M., Hirano, S., and Liu, F.-C. (2014). Dual role for Islet-1 in promoting striatonigral and repressing striatopallidal genetic programs to specify striatonigral cell identity. Proc Natl Acad Sci U S A 111, E168–E177. 10.1073/pnas.1319138111.

21. Kiecker, C., and Lumsden, A. (2004). Hedgehog signaling from the ZLI regulates diencephalic regional identity. Nat Neurosci 7, 1242–1249. 10.1038/nn1338.

22. Guo, Q., and Li, J.Y.H. (2019). Defining developmental diversification of diencephalon neurons through single cell gene expression profiling. Development 146, dev174284. 10.1242/dev.174284.

23. Nguyen, Q.-H., Tran, H.-N., and Jeong, Y. (2024). Regulation of neuronal fate specification and connectivity of the thalamic reticular nucleus by the Ascl1-Isl1 transcriptional cascade. Cell Mol Life Sci 81, 478. 10.1007/s00018-024-05523-6.

24. Vue, T.Y., Aaker, J., Taniguchi, A., Kazemzadeh, C., Skidmore, J.M., Martin, D.M., Martin, J.F., Treier, M., and Nakagawa, Y. (2007). Characterization of progenitor domains in the developing mouse thalamus. Journal of Comparative Neurology 505, 73–91. 10.1002/cne.21467.

25. Jager, P., Ye, Z., Yu, X., Zagoraiou, L., Prekop, H.-T., Partanen, J., Jessell, T.M., Wisden, W., Brickley, S.G., and Delogu, A. (2016). Tectal-derived interneurons contribute to phasic and tonic inhibition in the visual thalamus. Nat Commun 7, 13579. 10.1038/ncomms13579.

26. Guo, Q., and Li, J.Y.H. (2019). Defining developmental diversification of diencephalon neurons through single cell gene expression profiling. Development 146, dev174284. 10.1242/dev.174284.

27. Englund, C., Fink, A., Lau, C., Pham, D., Daza, R.A.M., Bulfone, A., Kowalczyk, T., and Hevner, R.F. (2005). Pax6, Tbr2, and Tbr1 are expressed sequentially by radial glia, intermediate progenitor cells, and postmitotic neurons in developing neocortex. J Neurosci 25, 247–251. 10.1523/JNEUROSCI.2899-04.2005.

28. Ratner, N., and Miller, S.J. (2015). A RASopathy gene commonly mutated in cancer: the neurofibromatosis type 1 tumour suppressor. Nat Rev Cancer 15, 290–301. 10.1038/nrc3911.

29. Mo, J., Moye, S.L., McKay, R.M., and Le, L.Q. (2022). Neurofibromin and suppression of tumorigenesis: beyond the GAP. Oncogene 41, 1235–1251. 10.1038/s41388-021-02156-y.

30. Mayes, D.A., Rizvi, T.A., Titus-Mitchell, H., Oberst, R., Ciraolo, G.M., Vorhees, C.V., Robinson, A.P., Miller, S.D., Cancelas, J.A., Stemmer-Rachamimov, A.O., et al. (2013). Nf1 loss and Ras hyperactivation in oligodendrocytes induce NOS-driven defects in myelin and vasculature. Cell Rep 4, 1197–1212. 10.1016/j.celrep.2013.08.011.

31. López-Juárez, A., Titus, H.E., Silbak, S.H., Pressler, J.W., Rizvi, T.A., Bogard, M., Bennett, M.R., Ciraolo, G., Williams, M.T., Vorhees, C.V., et al. (2017). Oligodendrocyte Nf1 Controls Aberrant Notch Activation and Regulates Myelin Structure and Behavior. Cell Rep 19, 545–557. 10.1016/j.celrep.2017.03.073.

32. Pan, Y., Hysinger, J.D., Yalçın, B., Lennon, J.J., Byun, Y.G., Raghavan, P., Schindler, N.F., Anastasaki, C., Chatterjee, J., Ni, L., et al. (2024). Nf1 mutation disrupts activity-dependent oligodendroglial plasticity and motor learning in mice. Nat Neurosci 27, 1555–1564. 10.1038/s41593-024-01654-y.

33. Emery, B., Agalliu, D., Cahoy, J.D., Watkins, T.A., Dugas, J.C., Mulinyawe, S.B., Ibrahim, A., Ligon, K.L., Rowitch, D.H., and Barres, B.A. (2009). Myelin gene regulatory factor is a critical transcriptional regulator required for CNS myelination. Cell 138, 172–185. 10.1016/j.cell.2009.04.031.

34. Zhu, Q., Zhao, X., Zheng, K., Li, H., Huang, H., Zhang, Z., Mastracci, T., Wegner, M., Chen, Y., Sussel, L., et al. (2014). Genetic evidence that Nkx2.2 and Pdgfra are major determinants of the timing of oligodendrocyte differentiation in the developing CNS. Development 141, 548–555. 10.1242/dev.095323.

35. Marie, C., Clavairoly, A., Frah, M., Hmidan, H., Yan, J., Zhao, C., Van Steenwinckel, J., Daveau, R., Zalc, B., Hassan, B., et al. (2018). Oligodendrocyte precursor survival and differentiation requires chromatin remodeling by Chd7 and Chd8. Proc Natl Acad Sci U S A 115, E8246–E8255. 10.1073/pnas.1802620115.

36. Snellings, D.A., Essuman, K., Finander, B., Goodman, E., Cambridge, C., Buecking, J., Chhouk, B., Cai, C., Sun, L., Ghosh, U., et al. (2026). Pervasive Somatic Mutations in NF1 Drive Cell Type and Spatially Specific Clonal Selection in Neurofibromatosis. Preprint at bioRxiv: The Preprint Server for Biology, 10.64898/2026.09.29.755447 10.64898/2026.09.29.755447.

37. Guardiola-Diaz, H.M., Ishii, A., and Bansal, R. (2012). Erk1/2 MAPK and mTOR signaling sequentially regulates progression through distinct stages of oligodendrocyte differentiation. Glia 60, 476–486. 10.1002/glia.22281.

38. Ishii, A., Furusho, M., and Bansal, R. (2013). Sustained activation of ERK1/2 MAPK in oligodendrocytes and schwann cells enhances myelin growth and stimulates oligodendrocyte progenitor expansion. J Neurosci 33, 175–186. 10.1523/JNEUROSCI.4403-12.2013.

39. Masland, R.H. (2012). The neuronal organization of the retina. Neuron 76, 266–280. 10.1016/j.neuron.2012.10.002.

40. Demb, J.B., and Singer, J.H. (2015). Functional Circuitry of the Retina. Annu Rev Vis Sci 1, 263–289. 10.1146/annurev-vision-082114-035334.

41. Sargoy, A., Barnes, S., Brecha, N.C., and Pérez De Sevilla Müller, L. (2014). Immunohistochemical and Calcium Imaging Methods in Wholemount Rat Retina. J Vis Exp, 51396. 10.3791/51396.

42. Baden, T., Berens, P., Franke, K., Román Rosón, M., Bethge, M., and Euler, T. (2016). The functional diversity of retinal ganglion cells in the mouse. Nature 529, 345–350. 10.1038/nature16468.

43. Tran, N.M., Shekhar, K., Whitney, I.E., Jacobi, A., Benhar, I., Hong, G., Yan, W., Adiconis, X., Arnold, M.E., Lee, J.M., et al. (2019). Single-Cell Profiles of Retinal Ganglion Cells Differing in Resilience to Injury Reveal Neuroprotective Genes. Neuron 104, 1039–1055.e12. 10.1016/j.neuron.2019.11.006.

44. Goetz, J., Jessen, Z.F., Jacobi, A., Mani, A., Cooler, S., Greer, D., Kadri, S., Segal, J., Shekhar, K., Sanes, J.R., et al. (2022). Unified classification of mouse retinal ganglion cells using function, morphology, and gene expression. Cell Rep 40, 111040. 10.1016/j.celrep.2022.111040.

45. Rousso, D.L., Qiao, M., Kagan, R.D., Yamagata, M., Palmiter, R.D., and Sanes, J.R. (2016). Two Pairs of ON and OFF Retinal Ganglion Cells Are Defined by Intersectional Patterns of Transcription Factor Expression. Cell Rep 15, 1930–1944. 10.1016/j.celrep.2016.04.069.

46. Liu, J., Reggiani, J.D.S., Laboulaye, M.A., Pandey, S., Chen, B., Rubenstein, J.L.R., Krishnaswamy, A., and Sanes, J.R. (2018). Tbr1 instructs laminar patterning of retinal ganglion cell dendrites. Nat Neurosci 21, 659–670. 10.1038/s41593-018-0127-z.

47. Tran, N.M., Shekhar, K., Whitney, I.E., Jacobi, A., Benhar, I., Hong, G., Yan, W., Adiconis, X., Arnold, M.E., Lee, J.M., et al. (2019). Single-Cell Profiles of Retinal Ganglion Cells Differing in Resilience to Injury Reveal Neuroprotective Genes. Neuron 104, 1039–1055.e12. 10.1016/j.neuron.2019.11.006.

48. Tang, Y., and Gutmann, D.H. (2023). Neurofibromatosis Type 1-Associated Optic Pathway Gliomas: Current Challenges and Future Prospects. Cancer Manag Res 15, 667–681. 10.2147/CMAR.S362678.

49. Jecrois, E.S., Zheng, W., Bornhorst, M., Li, Y., Treisman, D.M., Muguyo, D., Huynh, S., Andrew, S.F., Wang, Y., Jiang, J., et al. (2021). Treatment during a developmental window prevents NF1-associated optic pathway gliomas by targeting Erk-dependent migrating glial progenitors. Dev Cell 56, 2871–2885.e6. 10.1016/j.devcel.2021.08.004.

50. Zhu, Y., Harada, T., Liu, L., Lush, M.E., Guignard, F., Harada, C., Burns, D.K., Bajenaru, M.L., Gutmann, D.H., and Parada, L.F. (2005). Inactivation of NF1 in CNS causes increased glial progenitor proliferation and optic glioma formation. Development 132, 5577–5588. 10.1242/dev.02162.

51. Uusitalo, E., Rantanen, M., Kallionpää, R.A., Pöyhönen, M., Leppävirta, J., Ylä-Outinen, H., Riccardi, V.M., Pukkala, E., Pitkäniemi, J., Peltonen, S., et al. (2016). Distinctive Cancer Associations in Patients With Neurofibromatosis Type 1. J Clin Oncol 34, 1978–1986. 10.1200/JCO.2015.65.3576.

52. Freret, M.E., and Gutmann, D.H. (2019). Insights into optic pathway glioma vision loss from mouse models of neurofibromatosis type 1. J Neurosci Res 97, 45–56. 10.1002/jnr.24250.

53. Kim, K.Y., Ju, W.K., Hegedus, B., Gutmann, D.H., and Ellisman, M.H. (2010). Ultrastructural characterization of the optic pathway in a mouse model of neurofibromatosis-1 optic glioma. Neuroscience 170, 178–188. 10.1016/j.neuroscience.2010.06.017.

54. Toonen, J.A., Ma, Y., and Gutmann, D.H. (2017). Defining the temporal course of murine neurofibromatosis-1 optic gliomagenesis reveals a therapeutic window to attenuate retinal dysfunction. Neuro Oncol 19, 808–819. 10.1093/neuonc/now267.

55. O’Sullivan, M.L., Puñal, V.M., Kerstein, P.C., Brzezinski, J.A., Glaser, T., Wright, K.M., and Kay, J.N. (2017). Astrocytes follow ganglion cell axons to establish an angiogenic template during retinal development. Glia 65, 1697–1716. 10.1002/glia.23189.

56. Perelli, R.M., O’Sullivan, M.L., Zarnick, S., and Kay, J.N. (2021). Environmental oxygen regulates astrocyte proliferation to guide angiogenesis during retinal development. Development 148, dev199418. 10.1242/dev.199418.

57. Tran, N.M., Shekhar, K., Whitney, I.E., Jacobi, A., Benhar, I., Hong, G., Yan, W., Adiconis, X., Arnold, M.E., Lee, J.M., et al. (2019). Single-Cell Profiles of Retinal Ganglion Cells Differing in Resilience to Injury Reveal Neuroprotective Genes. Neuron 104, 1039–1055.e12. 10.1016/j.neuron.2019.11.006.

58. A high-resolution transcriptomic and spatial atlas of cell types in the whole mouse brain - PubMed https://pubmed.ncbi.nlm.nih.gov/38092916/.

59. Zhang, M., Pan, X., Jung, W., Halpern, A.R., Eichhorn, S.W., Lei, Z., Cohen, L., Smith, K.A., Tasic, B., Yao, Z., et al. (2023). Molecularly defined and spatially resolved cell atlas of the whole mouse brain. Nature 624, 343–354. 10.1038/s41586-023-06808-9.

60. Wang, Q., Ding, S.-L., Li, Y., Royall, J., Feng, D., Lesnar, P., Graddis, N., Naeemi, M., Facer, B., Ho, A., et al. (2020). The Allen Mouse Brain Common Coordinate Framework: A 3D Reference Atlas. Cell 181, 936–953.e20. 10.1016/j.cell.2020.04.007.

61. Clifton, K., Anant, M., Aihara, G., Atta, L., Aimiuwu, O.K., Kebschull, J.M., Miller, M.I., Tward, D., and Fan, J. (2023). STalign: Alignment of spatial transcriptomics data using diffeomorphic metric mapping. Nat Commun 14, 8123. 10.1038/s41467-023-43915-7.

62. Jiang, L., Tan, Z.C., Grabski, I.N., Hao, Y., Nakatsuka, N., Sarkar, S., Shenoy, A., and Satija, R. (2026). Reconstructing developmental and disease progression with sample-level embeddings. Cell 0. 10.1016/j.cell.2026.10.018.

63. Tam, L.T., Ng, N.N., McKenna, E.S., Bruckert, L., Yeom, K.W., and Campen, C.J. (2021). Effects of Age on White Matter Microstructure in Children With Neurofibromatosis Type 1. J Child Neurol 36, 894–900. 10.1177/08830738211008736.

64. Pan, Y., Hysinger, J.D., Yalçın, B., Lennon, J.J., Byun, Y.G., Raghavan, P., Schindler, N.F., Anastasaki, C., Chatterjee, J., Ni, L., et al. (2024). Nf1 mutation disrupts activity-dependent oligodendroglial plasticity and motor learning in mice. Nat Neurosci 27, 1555–1564. 10.1038/s41593-024-01654-y.

65. Asleh, J., Shofty, B., Cohen, N., Kavushansky, A., López-Juárez, A., Constantini, S., Ratner, N., and Kahn, I. (2020). Brain-wide structural and functional disruption in mice with oligodendrocyte-specific Nf1 deletion is rescued by inhibition of nitric oxide synthase. Proc Natl Acad Sci U S A 117, 22506–22513. 10.1073/pnas.2008391117.

66. Cai, J., Chen, Y., Cai, W.-H., Hurlock, E.C., Wu, H., Kernie, S.G., Parada, L.F., and Lu, Q.R. (2007). A crucial role for Olig2 in white matter astrocyte development. Development 134, 1887–1899. 10.1242/dev.02847.

67. Li, X., Liu, G., Yang, L., Li, Z., Zhang, Z., Xu, Z., Cai, Y., Du, H., Su, Z., Wang, Z., et al. (2021). Decoding Cortical Glial Cell Development. Neurosci Bull 37, 440–460. 10.1007/s12264-021-00640-9.

68. Arnljots, U., Nilsson, M., Bolzani, R., Benassi, M., Sandvik, U., Munoz, D.M., Blomgren, K., and Hellgren, K. (2024). Optical coherence tomography of the macular ganglion cell layer in children with neurofibromatosis type 1 is a useful tool in the assessment for optic pathway gliomas. PLoS One 19, e0305548. 10.1371/journal.pone.0305548.

69. Touzé, R., Abitbol, M.M., Bremond-Gignac, D., and Robert, M.P. (2021). RETINAL VASCULAR ABNORMALITIES IN CHILDREN WITH NEUROFIBROMATOSIS TYPE 1. Retina 41, 2589–2595. 10.1097/IAE.0000000000003234.

70. Chun, B.Y., Yoon, J.H., Son, B.J., Hwang, S.-K., and Lim, H.T. (2020). Congenital abnormalities of the retinal vasculature in neurofibromatosis type I. Sci Rep 10, 12865. 10.1038/s41598-020-69852-9.

71. O’Sullivan, M.L., Puñal, V.M., Kerstein, P.C., Brzezinski, J.A., Glaser, T., Wright, K.M., and Kay, J.N. (2017). Astrocytes Follow Ganglion Cell Axons to Establish an Angiogenic Template During Retinal Development. Glia 65, 1697–1716. 10.1002/glia.23189.

72. Qin, S., Ware, S.M., Waclaw, R.R., and Campbell, K. (2017). Septal contributions to olfactory bulb interneuron diversity in the embryonic mouse telencephalon: role of the homeobox gene Gsx2. Neural Dev 12, 13. 10.1186/s13064-017-0090-5.

73. Toresson, H., Potter, S.S., and Campbell, K. (2000). Genetic control of dorsal-ventral identity in the telencephalon: opposing roles for Pax6 and Gsh2. Development 127, 4361–4371. 10.1242/dev.127.20.4361.

74. Brannan, C.I., Perkins, A.S., Vogel, K.S., Ratner, N., Nordlund, M.L., Reid, S.W., Buchberg, A.M., Jenkins, N.A., Parada, L.F., and Copeland, N.G. (1994). Targeted disruption of the neurofibromatosis type-1 gene leads to developmental abnormalities in heart and various neural crest-derived tissues. Genes Dev 8, 1019–1029. 10.1101/gad.8.9.1019.

75. Zhuo, L., Theis, M., Alvarez-Maya, I., Brenner, M., Willecke, K., and Messing, A. (2001). hGFAP-cre transgenic mice for manipulation of glial and neuronal function in vivo. Genesis 31, 85–94. 10.1002/gene.10008.

76. Talley, M.J., Nardini, D., Ehrman, L.A., Lu, Q.R., and Waclaw, R.R. (2023). Distinct requirements for Tcf3 and Tcf12 during oligodendrocyte development in the mouse telencephalon. Neural Dev 18, 5. 10.1186/s13064-023-00173-z.

77. Waclaw, R.R., Ehrman, L.A., Pierani, A., and Campbell, K. (2010). Developmental Origin of the Neuronal Subtypes That Comprise the Amygdalar Fear Circuit in the Mouse. J Neurosci 30, 6944–6953. 10.1523/JNEUROSCI.5772-09.2010.

78. Klein, S., Staring, M., Murphy, K., Viergever, M.A., and Pluim, J.P.W. (2010). elastix: A Toolbox for Intensity-Based Medical Image Registration. IEEE Transactions on Medical Imaging 29, 196–205. 10.1109/TMI.2009.2035616.

79. Pachitariu, M., Rariden, M., and Stringer, C. (2025). Cellpose-SAM: superhuman generalization for cellular segmentation. Preprint at bioRxiv, 10.1101/2025.04.28.651001 10.1101/2025.04.28.651001.

80. Korsunsky, I., Millard, N., Fan, J., Slowikowski, K., Zhang, F., Wei, K., Baglaenko, Y., Brenner, M., Loh, P., and Raychaudhuri, S. (2019). Fast, sensitive and accurate integration of single-cell data with Harmony. Nat Methods 16, 1289–1296. 10.1038/s41592-019-0619-0.

81. Blondel, V.D., Guillaume, J.-L., Lambiotte, R., and Lefebvre, E. (2008). Fast unfolding of communities in large networks. J. Stat. Mech. 2008, P10008. 10.1088/1742-5468/2008/10/P10008.

82. McInnes, L., Healy, J., and Melville, J. (2020). UMAP: Uniform Manifold Approximation and Projection for Dimension Reduction. Preprint at arXiv, 10.48550/arXiv.1802.03426 10.48550/arXiv.1802.03426.

83. Street, K., Risso, D., Fletcher, R.B., Das, D., Ngai, J., Yosef, N., Purdom, E., and Dudoit, S. (2018). Slingshot: cell lineage and pseudotime inference for single-cell transcriptomics. BMC Genomics 19, 477. 10.1186/s12864-018-4772-0.

84. Wang, Q., Ding, S.-L., Li, Y., Royall, J., Feng, D., Lesnar, P., Graddis, N., Naeemi, M., Facer, B., Ho, A., et al. (2020). The Allen Mouse Brain Common Coordinate Framework: A 3D Reference Atlas. Cell 181, 936–953.e20. 10.1016/j.cell.2020.04.007.

85. Clifton, K., Anant, M., Aihara, G., Atta, L., Aimiuwu, O.K., Kebschull, J.M., Miller, M.I., Tward, D., and Fan, J. (2023). STalign: Alignment of spatial transcriptomics data using diffeomorphic metric mapping. Nat Commun 14, 8123. 10.1038/s41467-023-43915-7.

